# High prevalence of fungicide resistance in *Botrytis cinerea* isolated from Australian small fruits

**DOI:** 10.64898/2026.12.03.771045

**Authors:** Nirmala Sharma, Lincoln A. Harper, Francisco J. Lopez-Ruiz

**Author notes:** **Corresponding author:** FLR.

## Abstract

**BACKGROUND:** *Botrytis cinerea,* the causal agent of gray mold, is a destructive broad host range pathogen of small fruits in Australia and worldwide. Canopy management and fungicide application are required for the control of *B. cinerea* in small fruits. Adequate management of *B. cinerea* relies on accurate knowledge of the distribution and severity of the disease. However, continuous application of single site fungicides can result in selection of fungicide resistant *B. cinerea* strains.

**RESULTS:** In 2021 - 2022, a total of 374 isolates were obtained from small fruit and strawberry transplants that were under conventional or organic management from across five different regions in Western Australia and Victoria, Australia. Total resistant frequencies for isolates from conventionally managed fruit; strawberries (*n* = 202), blueberries (*n* = 18), raspberry (*n* = 11), blackberries (*n* = 9), table grapes (*n* = 67) and strawberry transplants (*n* = 27) were 99, 72, 100, 100, 100, and 37%, respectively. Total resistance frequencies for organically managed fruit; strawberries (*n* = 26) and blueberries (*n* = 14) were 69 and 14%, respectively. Resistance characterised in this study was associated with previously published genotypes in the fungicide target genes *Cytb* (G143A), *SdhB* (P225F, N230I, H272R/Y), *SdhC* (P80H), *SdhD* (V9A), *Bos1* (I365S/N, Q369P + N373S, I365S + Q369P, F127S + I365N), *Pos5* (L412F), *Mdl1* (S466R), *B-tub* (E198A), and *Erg27* (F412C/I/S). Pydiflumetofen was the most effective overall at controlling strains with or without changes in the *sdh* genes. Species identification using a cleaved amplified polymorphic sequence (CAPS) test, showed the presence of *B. fragariae* isolates (*n* = 8) originating only from runner samples.

**CONCLUSION:** Resistance frequencies observed in this study were generally higher when compared published reports in small fruits. This report provides data on the status of fungicide resistance in *B. cinerea* across Australian small fruits, with a focus on conventionally managed strawberry. This work could ultimately assist the development of resistance management strategies in small fruits.

## 1 INTRODUCTION

*Botrytis cinerea* Pers. (teleomorph *Botryotinia fuckeliana)* is a broad range necrotrophic fungus responsible for gray mold disease. *B. cinerea* can infect over 1400 hosts, including many economically important small fruits (e.g. strawberries, blueberries, raspberries and blackberries), ornamental flowers and vegetables (Elad, Pertot, et al., 2016). *B. cinerea* can infect various plant parts and can cause important pre- and post-harvest losses (Dean et al., 2012; Elad, Vivier, et al., 2016; Oshima et al., 2002). *B. cinerea* has been considered second to *Magnaporthe oryzae* (causal agent of rice blast) in terms of scientific and economic importance (Dean et al., 2012). It has also been suggested that *B. cinerea* is one of the most important post-harvest pathogens in vegetables and fruits (Hua et al., 2018). Weiberg et al. (2013) reported that globally, around 883 million metric tonnes of fruit were damaged due to *B. cinerea*, which has an approximate value of $US10 Billion. *Botrytis* is the most damaging fungal disease in small fruits such as strawberry (Petrasch et al., 2019)

Various *Botrytis* spp. can produce similar disease symptoms within the *Botrytis* cryptic species complex (BCSC) (Fournier et al., 2005; Fournier et al., 2003). In small fruit, *B. californica*, *B. caroliniana*, *B. fragariae*, *B. pelargonii*, *B. pseudocinerea,* and *B. mali* have been found as gray mold (Dowling et al., 2017; Li, 2015; Maghsoodi et al., 2025; Plesken et al., 2015; Rupp et al., 2017; Saito et al., 2016). Molecular analyses e.g. cleaved amplified polymorphic sequence (CAPS) (Staats et al., 2005) or gene sequencing, are reliable methods to distinguish these cryptic species (Fekete et al., 2012; Fournier et al., 2003; Walker et al., 2011).

Typical cultural practices that contribute to mitigate the environmental conditions suitable for *B. cinerea* infection and establishment in small fruit include i) limiting leaf wetness by growing fruit under protection instead of in the open (Xiao et al., 2001), ii) reducing humidity by covering crop beds with polyethylene (Saks et al., 1996) and decreasing canopy and planting density (Legard et al., 2000; Trolinger & Strider, 1984), and iii) reducing conidiation by using near-UV blocking film for polyethylene tunnels (West et al., 2000). Chemical management of *B. cinerea* in small fruits is based on the use of single-site fungicides (Cosseboom et al., 2020; Weber & Entrop, 2011; Weber & Petridis, 2023). CropLife Australia describes the following registered actives are for the control the *Botrytis* in small fruit: methyl benzimidazole carbamates (MBC, Group 1), dicarboximides (DC, Group 2), de-methylation inhibitors (DMI, Group 3), succinate dehydrogenase inhibitors (SDHI, Group 7), anilinopyrimidines (AP, Group 9), quinone outside inhibitors (QoI, Group 11), phenylpyrroles (PP, Group 12), keto-reductase inhibitors (KRI, Group 17), chitin synthase inhibitor (Group 19), quinoline inside inhibitor (QiI, Group 21) and dihydroorotate dehydrogenase inhibitor (DHODHI, Group 52).

Globally, fungicide resistance is widespread in major crop pathogens due to the overuse of single site fungicides (Corkley et al., 2022; Hu & Chen, 2021). *B. cinerea* is prone to fungicide resistance due to the pathogen’s polymorphic nature, ability to produce high volumes of asexual conidia and short life cycle (Brent & Hollomon, 1998; Konstantinou et al., 2015). A plethora of target site modifications and overexpression of some specific transporters are responsible for the numerous cases of *B. cinerea* resistance to multiple single-site fungicides reported in the literature (Cosseboom & Hu, 2021; Harper, Paton, Hall, McKay, Oliver, & Lopez-Ruiz, 2022; Maia et al., 2021; Shao et al., 2021; Weber & Petridis, 2023). Once selected, resistant *B. cinerea* populations can easily spread to neighbouring crops through wind dispersal or on strawberry transplants (Cosseboom et al., 2019; Fitt et al., 1985; Makris et al., 2022; Oliveira et al., 2017). Recently, resistance to DC, SDHI, AP, QoI, PP and KRI fungicides has been characterised in organically managed strawberry farms (Baggio et al., 2018; Cosseboom et al., 2019; Makris et al., 2022).

In Australia, there is currently a knowledge gap on the resistance status of *B. cinerea* in small fruits. This study aims to provide an insight into the current situation of fungicide resistance through the analysis of *B. cinerea* isolates generated from retail sourced small fruit samples from conventional and organic production. An isolate collection was screened against fungicides from eight different chemical groups, and resistance associated genes were assessed for mutations.

## 2 MATERIALS AND METHODS

### 2.1 Fungal isolates

During 2021 - 2022, samples from five different small fruit crops: table grapes, strawberries, blueberries, raspberries, and blackberries, were sourced from retailers in Perth (Western Australia, Australia) (Table 1). Strawberry transplants were obtained from local Perth growers, but all originated from Victoria and Queensland (Table 1). Fruit samples and transplants were placed in disinfested (70% ethanol) plastic trays lined with moist tissue paper and covered in plastic cling film. The fruits and transplants were incubated at room temperature to allow for the expression of *Botrytis spp*. Following incubation for at least two days, sterile forceps were used to transfer expressing *Botrytis* mycelia to potato dextrose agar (PDA; BD, USA). Only one transfer was undertaken for each individual fruit or transplant that showed apparent *Botrytis* infection. Inoculated PDA plates were incubated in the dark at room temperature for at least two days, to allow for mycelial growth. *Botrytis spp.* were then sub-cultured onto fresh PDA and exposed to near-UV light under a 12 h light/dark cycle for 5 - 7 days to allow sufficient growth and sporulation of the cultures. Single conidia were transferred from each of the sporulating fungal cultures to PDA plates using a dissecting microscope and a sterile 25G needle (Terumo Corporation, Japan) and inoculated as above. For each isolate, mycelial plugs were excised from the actively growing colony margins and placed in 2 mL microcentrifuge tubes containing distilled water. Isolates were stored at 4 °C.

**Table 1.** Geographical and host details for *B.* cinerea and *B. fragariae* isolates characterised in this study.

| **State** | **Region** | **No. of Source/s** | **Blueberry** |  | **Strawberry** |  | **Blackberry** | **Raspberry** | **Table grape** | **Runners** | **Total** |
|  |  |  | **Conventional** | **Organic** | **Conventional** | **Organic** |  |  |  |  |  |
|---|---|---|---|---|---|---|---|---|---|---|---|
| WA | Great southern | 2 | 0 | 0 | 6 | 10 | 0 | 0 | 0 | 0 | 16 |
|  | Perth metropolitan area | 16 | 0 | 14 | 185 | 9 | 0 | 0 | 0 | 0 | 208 |
|  | Peel | 2 | 0 | 0 | 0 | 7 | 0 | 0 | 19 | 0 | 26 |
|  | Southwest | 1 | 11 | 0 | 0 | 0 | 0 | 0 | 0 | 0 | 11 |
|  | Unknown | 2 | 7 | 0 | 11 | 0 | 9 | 11 | 6 | 0 | 6 |
| Vic | Greater Melbourne | 1 | 0 | 0 | 0 | 0 | 0 | 0 | 0 | 8 + 1* | 47 |
| Qld | Unknown | 1 | 0 | 0 | 0 | 0 | 0 | 0 | 0 | 11 + 7* | 18 |
| Unknown | Unknown | 2 | 0 | 0 | 0 | 0 | 0 | 0 | 42 | 0 | 42 |
| Total |  | 21 | 18 | 14 | 202 | 26 | 9 | 11 | 67 | 27 | 374 |

\*Indicates *B. fragariae* isolates found (*n*=8). WA – Western Australia, Vic – Victoria, Qld – Queensland.

### 2.2 *Botrytis* species identification

To determine *Botrytis* species, a 1120 bp fragment of gene *HSP60* was amplified from each isolate (*N* = 374) and subjected to cleaved amplified polymorphic sequence (CAPS) analysis through digestion with restriction enzyme *Bts*CI (New England Biolabs, USA). To amplify the fragment, the primer pair HSP60for+/HSP60rev+ (Table S1) (Staats et al., 2005) was used with quick extraction DNA and the conditions described for the MyTaq™ method described above, and an annealing temperature of 58 °C and an extension of 90 s (Table S1). Isolates Bc-7 (*B. cinerea*), B-555 (*B. medusae*) and Bp-362 (*B. pseudocinerea*) were used as controls (Harper, Paton, Hall, McKay, Oliver and Lopez-Ruiz (2022). Digestion of the product was carried out in a total volume of 10 µL which included 1 µL of 10 x CutSmart^®^ buffer (New England Biolabs, USA), 0.3 µL of *BtsCI* restriction enzyme, 1 µL of amplified *HSP60* PCR product and 7.7 µL of dH_2_O. The reactions were incubated at 37 °C for 2 h, and the products were confirmed in a 2 % agarose gel. To confirm the presence of *B. fragariae* from the HSP60 CAPS test, the *G3PDH* and *RPB2* genes were amplified and sequenced for three isolates (Bf -2232, Bf-2249 and Bf-2252). The genes were amplified with the primer pairs G3PDHfor+/G3PDHrev+ and RPB2for+/RPB2rev+ (Table S1) (Staats et al., 2005). PCR amplification was carried out as described above with an extension time of 1 min and annealing temperatures of 64 and 55 °C for *G3PDH* and *RPB2*, respectively. Amplified products were visualised and sequenced as described above. Sequences were aligned in Geneious to the *B. fragariae* reference sequences KX429700 *(G3PDH*) and KX429706 *(RPB2)* (Fig. S1).

### 2.3 Phenotypic analysis of isolates using a discriminatory concentration agar assay

Isolates were screened using the fungicide discriminatory concentration method described by Harper et al., (2022), with some modifications. Technical grade fungicides and discriminatory concentrations selected for testing were azoxystrobin (Grace, Australia), boscalid (Sigma-Aldrich, US), carbendazim (Sigma-Aldrich, US), fenhexamid (Bayer, Germany), fludioxonil (Sigma-Aldrich, US), iprodione (Sigma-Aldrich, US), pyrimethanil (Bayer, Germany) and tebuconazole (Bayer, Germany) at 5, 2, 1, 1, 0.1, 3, 0.4 and 3 µg ml^-1^, respectively. The boscalid discriminatory concentration was adjusted to reduce the occurrence of false positives and the discriminatory concentration for carbendazim was 1 µg ml^-1^ (Sun et al., 2010). All fungicides tested were registered in Australia for *Botrytis* control across small fruit, except for carbendazim. All fungicides were analysed in yeast soluble starch media (Fillinger et al., 2008) with agar (12.5%) (YSSA) except for pyrimethanil and boscalid. For pyrimethanil, testing was required on YSSA without yeast extract (YSSA-YA). For boscalid, the glucose free yeast bacto acetate (YBA) agar was used (Stammler & Speakman, 2006; Weber & Hahn, 2011). Salicylhydroxamic acid (SHAM; Sigma-Aldrich, USA) at 400 µmol L^-1^ was added to media when testing against azoxystrobin (Harper et al., 2022). Previously characterised resistant (Bc-128, Bc-156 and Bc-388) and sensitive (Bc-7 and Bc-385) isolates were used as controls (Harper et al., 2022). Briefly, isolates were inoculated to each media using plugs stored at 4 °C. Inoculated plates were incubated in the dark at room temperature for three days. After incubation, two 4 mm plugs from actively growing colonies of six isolates were transferred to 90 mm plates amended with different fungicide DCs. Inoculated plates were incubated in the dark for three days and radial growth scored each day.

### 2.4 DNA extraction, amplification and sequencing of resistance associated genes

A selection of isolates which exhibited resistance against azoxystrobin, boscalid, iprodione, pyrimethanil, fenhexamid, carbendazim, tebuconazole and fludioxonil, were genotyped for the resistance associated genes: *CytB*, *SdhB/SdhC/SdhD*, *Bos1*, *Pos5*, *Mdl1*, *Erg27*, *β-tubulin*, *Cyp51* and *Mrr1*, respectively. A selection of boscalid resistant isolates were genotyped for *SdhB* only. Sequences were aligned to the relevant reference genes to ascertain non-synonymous changes. Isolates were sporulated as described above and DNA extracted using a BioSprint DNA plant kit (QIAGEN, Germany) protocol described by Harper et al., (2022) or using a quick extraction method adapted from Dodhia et al. (2021). Briefly, 100 -200 µL volumes of biomass from each isolate were scraped off from a PDA plate and transferred to 1.5 and 2 mL safe lock microcentrifuge tubes (Eppendorf, Germany) for BioSprint and quick extraction methods (Dodhia et al., 2021), respectively. For the BioSprint method, tubes were frozen in liquid nitrogen, and a sterile micro pestle was used to grind the fungal biomass. DNA was extracted using a BioSprint 15 instrument as per the manufacturer’s instructions. The quick DNA extraction method was used based on the method described in Dodhia et al. (2021). Briefly, 400 µL of lysis buffer (1.5% sodium chloride, 0.5% sodium dodecyl sulfate) and 1steel ball bearing was added. Each tube was then shaken for 1 min at 30 vibrations per second in a MM200 mixer mill (Retsch, Germany). The resulting mixture was diluted by a factor of 100 in TE buffer (pH 8.0) for subsequent amplification. PCR and sequencing of resistance associated genes was carried out using the MyTaq™ (Bioline, UK) protocol as described by Harper et al. (2021) or a Q5^®^ high-fidelity DNA polymerase (New England Biolabs, USA) protocol. Q5 The Q5^®^ high-fidelity DNA polymerase protocol was used if the MyTaq™ protocol failed due to template quality or quantity issues. Primers and annealing temperatures used to amplify resistance associated genes are detailed in Table S1. Briefly, the total volume of MyTaq™ PCR mixture was 25 µL, which included 5 µL of 5x MyTaq™ reaction buffer (Bio-line, UK), 0.5 µM of each primer, and 0.125 µL of MyTaq™ polymerase (Bio-line, UK). The total volume of Q5^®^ High fidelity DNA polymerase PCR mixture was 25 µL, which included 5 µL of 5x Q5^®^ reaction buffer, 0.5 µM of each primer, 0.05 µM of each deoxynucleotide triphosphate, and 0.25 µL of Q5^®^ High fidelity DNA polymerase. For both PCR mixtures, 1.25 or 2.5 µL of BioSprint and quick extraction DNA was added, respectively. PCR was undertaken in an Eppendorf thermocycler model 5344 (Germany). Thermal cycling conditions for MyTaq™ PCR was an initial denaturation at 94 °C for 30 s, followed by 37 cycles of 94 °C for 10 s, an annealing step at 57 - 58 °C for 30 s, and extension step at 72 °C for 1 - 3 min. Thermal cycling parameters for Q5^®^ PCR was an initial denaturation at 98 °C for 30 s, followed by 35 cycles at 98 °C for 10 s, 59 °C for 30 s, and 72 °C for 30 for 1 – 3 min followed by a final extension at 72 °C for 2 min. Amplified genes were confirmed by electrophoresis on a 1% agarose gel. PCR products were sequenced by Macrogen Inc (South Korea) using the Applied Biosystems ABI3730XL DNA Analyzer 96-Capillary Array (Thermo Fisher Scientific, USA). Sequencing analysis was carried out using Geneious software 6.1.8 (Biomatters, New Zealand.). To construct consensus sequences, primer reads were aligned to reference sequences for *Cytb* (AB262969), *SdhB* (AY726618), *SdhC* (*B. cinerea* B05.10 chromosome 02; CP009806), *SdhD* (*B. cinerea* B05.10 chromosome 05; CP009809), *Bos1* (AF435964), *Pos5* (*B. cinerea* B05.10 chromosome 10; CP009814), *Mdl1* (*B. cinerea* B05.10 chromosome 16; CP009820), *Erg27* (AY220532), *β-tubulin* (*B. cinerea* T4 super contig; FQ790278), *Cyp51* (AF279912) and *Mrr1* (*B. cinerea* B05.10 chromosome 5; CP009809).

### 2.4 Characterising boscalid, penthiopyrad fluopyram, isofetamid and pydiflumetofen, sensitivity associated with *sdhB*, *sdhC* and *sdhD* genotypes

Due to the large number of different mutations identified in boscalid resistant isolates, boscalid, fluopyram, pydiflumetofen, isofetamid and penthiopyrad EC_50_ testing was undertaken on a subset of 16 isolates that encompassed WT strains and C-H1, B-225F and C-P80H haplotypes. The sporulation and conidial harvesting procedure was carried out as described by Harper et al. (2019). The microtiter plate assay was undertaken as described by Mair et al. (2016), with some modifications. Fungicide concentration ranges adjusted to capture the different sensitivity responses are shown in Table S2. Briefly, each well was dispensed with 95 μL of a mixture of fungicide stocks at a final concentration 0.5% (v/v) combined with liquid YBA, and Tween 20 (Sigma-Aldrich, USA) at a final concentration 0.05% (v/v). Each well was inoculated with 5 μL of 10^5^ mL^-1^ conidial suspension produced as previously described by Harper et al. (2019). For zero fungicide controls ethanol solvent was added. A minimum of two biological and two technical replicates were tested for each isolate. Optical density (OD) was measured at a wavelength of 450 nm in Synergy HT microplate reader (BioTek, USA), using area scan settings. An initial OD measurement was taken immediately after conidial inoculation and again after 96 h of incubation in the dark at room temperature. EC_50_ values were calculated by linear regression of log_10_-transformed percentage inhibitions and fungicide concentrations. Statistical analysis was conducted in SPSS statistics 31.0.0.0 (IBM, USA). To account for heteroscedasticity, all fungicide sensitivity data were log10-transformed before analysis. To separate mean EC_50_ values between each resistant and sensitive isolates, a Mann-Whitney *U*-test (*P* = 0.05) was used. Resistant factors (RFs) were calculated by dividing the mean resistant EC_50_ of one or more strains by the mean EC_50_ of sensitive isolates.

## 3 RESULTS

### 3.1 Isolation and identification of *Botrytis* species from various small fruits and strawberry transplants

A total of 374 isolates were obtained in this study (Table 1). A *HSP60* CAPS test was used to distinguish between *B. cinerea* and *B. fragariae* species (Fig. 1). The analysis of all isolates revealed only eight exhibiting a *Botrytis fragariae* profile (Table 1, Fig. 1, data not shown). Three of the isolates (Bf-2232, Bf-2249 and Bf-2252) that the CAPS test identified as belonging to the *B. fragariae* species, were confirmed by sequencing the *RPB2* and *G3PDH* genes and comparing the sequences to reference genes (Fig. S1, Table S3). All *B. fragariae* isolates originated from strawberry transplants from Vic or Qld (Table 1).

**Figure 1.**
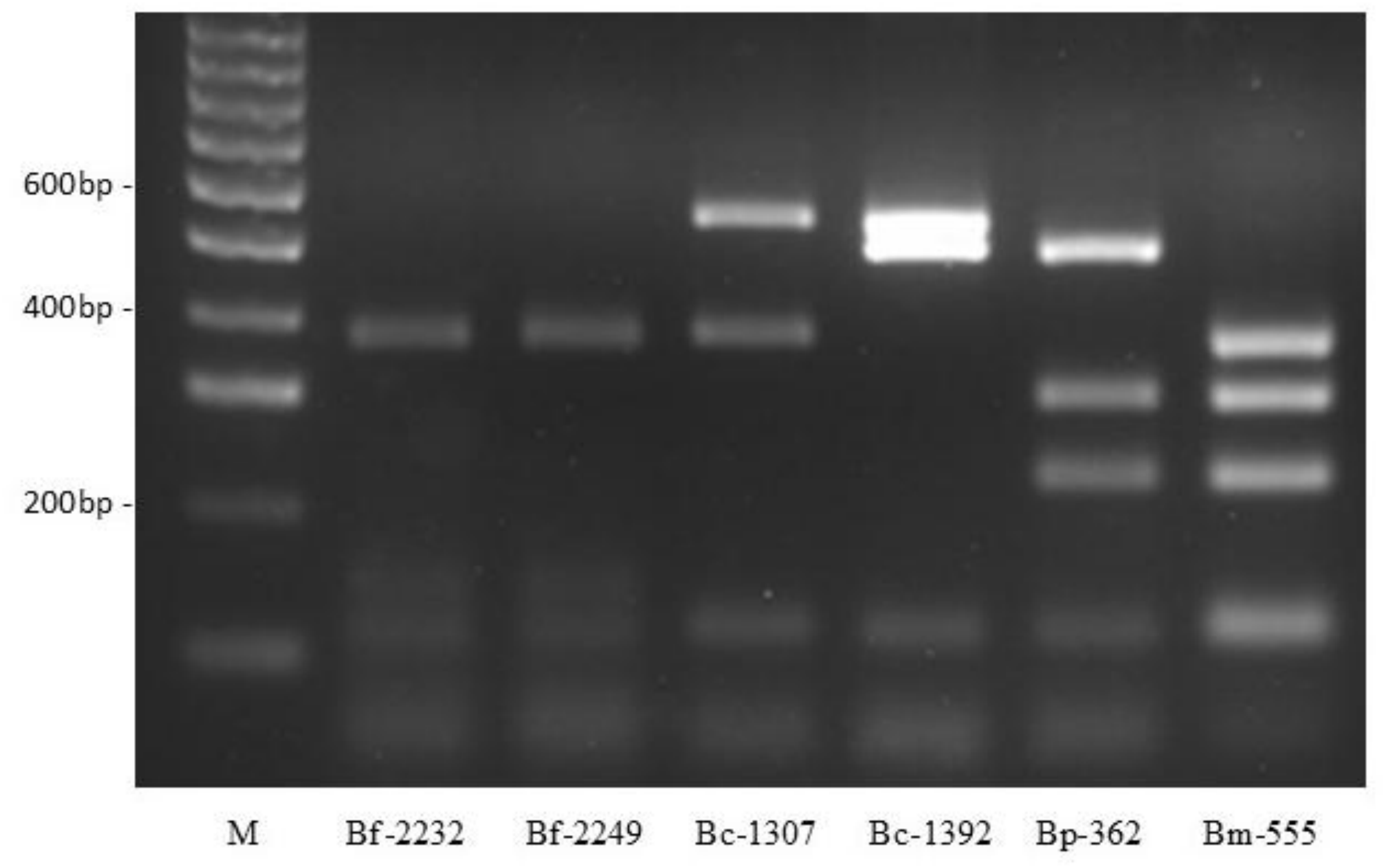
Heat shock protein (*HSP60*) cleaved amplified polymorphic sequence (CAPS) test using *Bts*CI. M – DNA marker, Bf – *B. fragariae*, Bc – *B. cinerea*, Bp – *B. pseudocinerea*, Bm – *B. medusae*.

### 3.2 Discriminatory concentration analysis reveals high resistance frequencies across most fungicides analysed

All isolates were tested by DC microtiter assay to determine frequencies of resistance to the carbendazim, iprodione, tebuconazole, boscalid, pyrimethanil, azoxystrobin, fludioxonil and fenhexamid. Results from the screening against the eight fungicides are shown in Figure 2. Generally, resistance frequencies were higher in isolates obtained from conventional farms (Fig. 2A, C, E – G). Isolates derived from organic strawberry and blueberry production, and from transplant material exhibited the lowest frequencies of resistance to most fungicides (Fig. 2B, D and H). Isolates from organic strawberry farms showed resistance frequencies comparable to that of conventional blueberries except for azoxystrobin that was higher in strawberry organic production (Fig. 2B and C). One grape isolate; Bc-1489, was found to be highly resistant to fludioxonil, exhibiting above average growth on 0.1 µg mL^-1^ (Fig. S2). Bc-1489 showed a very poor sporulation ability but appeared to revert in a sectoring manner to produce a normal sporulation pattern (Fig. S2). The eight *B. fragariae* isolates showed a DC profile like that of *B. cinerea* sensitive isolates to all fungicides tested (Table S3). The frequencies of isolates simultaneously resistant (multi-resistant) to analysed fungicides are shown in Fig. 3. Similarly, there was a higher frequency of multi-resistance in isolates from conventional production compared to those with an organic or transplant origin. There were forty-five different phenotypes across the whole collection with isolates resistant to 4 – 6 fungicides having a higher prevalence (Fig. 3; Table S3).

**Figure 2.**
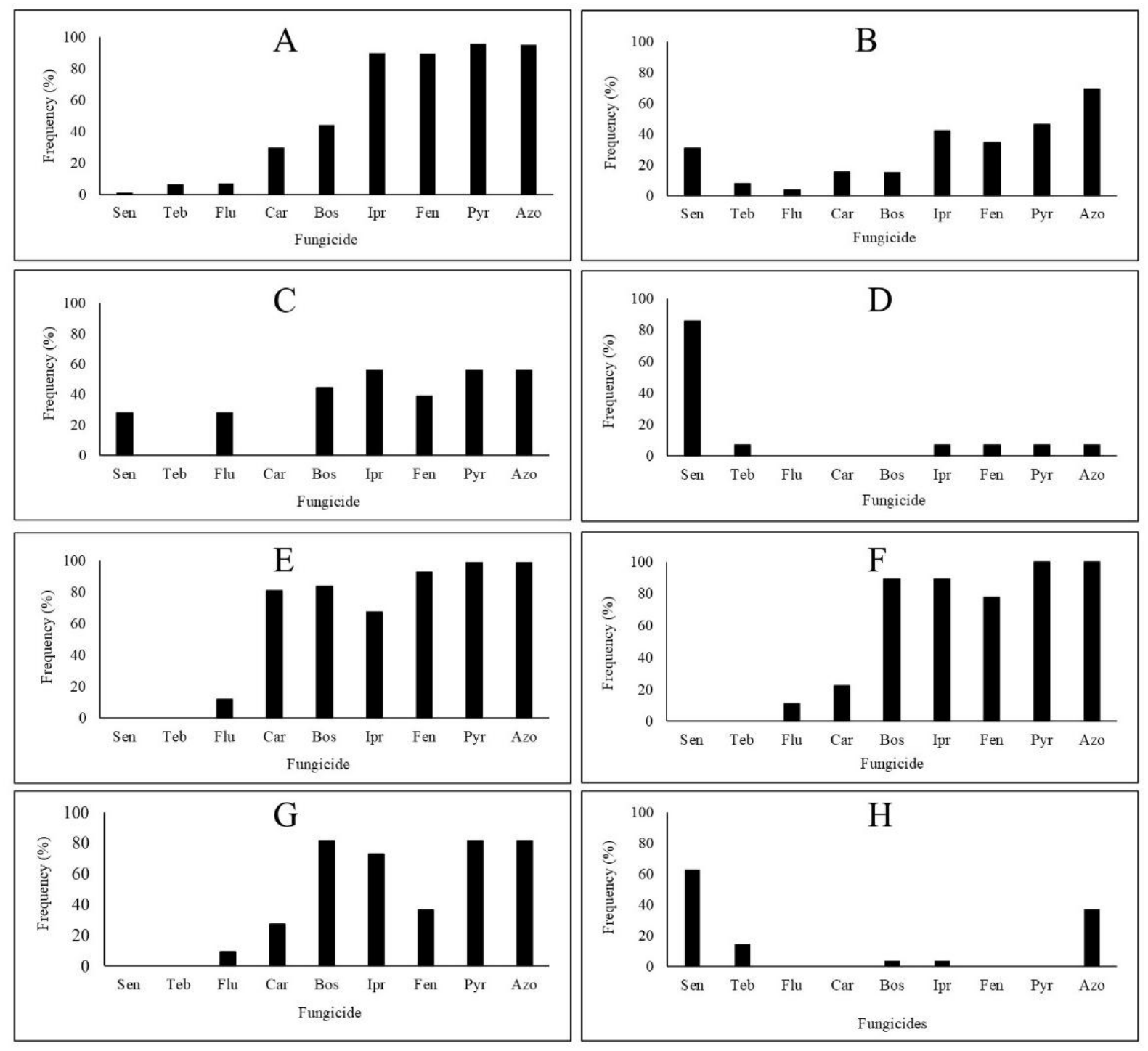
Frequency of resistant isolates across eight different fungicides. (A) conventional strawberry, (B) organic strawberry, (C) conventional blueberry, (D) organic blueberry, (E) grapes, (F) blackberry, (G) raspberry, (H) strawberry transplants. This figure does not consider multi-resistant isolates. Sen, sensitive; Teb, tebuconazole; Flu, fludioxonil; Car, carbendazim; Bos, boscalid; Ipr, iprodione; Fen, fenhexamid; Pyr, pyrimethanil; Azo, azoxystrobin.

**Figure 3.**
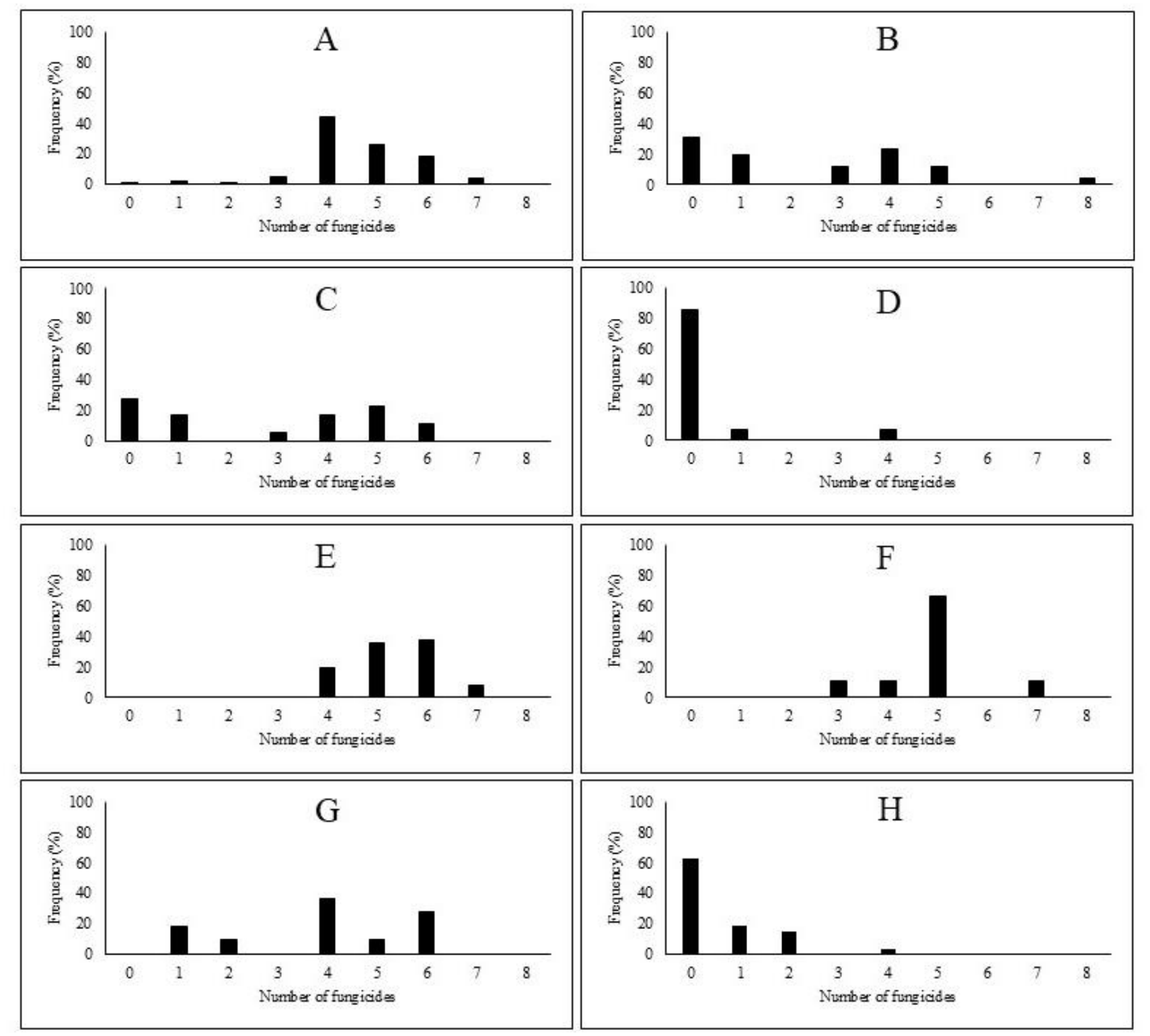
Frequency of isolates simultaneously resistant to 0 – 8 fungicides. (A) conventional strawberry, (B) organic strawberry, (C) conventional blueberry, (D) organic blueberry, (E) grapes, (F) blackberry, (G) raspberry, (H) strawberry transplants.

### 3.3 Mutations associated with resistance across seven chemical classes

Fungicide resistance associated genes *Cytb*, *SdhB*, *SdhC*, *SdhD*, *Bos1*, *Pos5*, *Mdl1*, *Erg27*, *β-tubulin*, *Cyp51* and *Mrr1* were genotyped in a selection of resistant isolates identified in the discriminatory concentration agar assay. Identified genotypes are summarised in Table 2. The nucleotide sequences generated in this study have been deposited in GenBank and are listed in Table S4. Our analysis revealed that globally described mutations E198A (*B-tub*), I365N/S (*Bos1*), H272R/Y (*SdhB*), L412F (*Pos5*) and G143A (*Cytb*) were found at high frequencies across nearly all hosts tested (Table 2). Genotyping of boscalid and iprodione resistance isolates showed five and eight different haplotypes, respectively. The analysis of the AP fungicide gene target *Pos5*, revealed the presence of mutation H186Y in one isolate. To the best of our knowledge, this mutation has not been described before. The highly resistant fludioxonil isolate Bc-1489 showed mutations F127S and I365N in the *Bos1* gene (Table 2). A selection of organic isolates harboured resistance associated mutations across all genes tested and three transplant isolates showed the G143A change (Table 2). No changes were found in *Cyp51* in thirteen tebuconazole resistant isolates that were tested (data not shown) (Table S4).

**Table 2.** Frequency of resistance associated mutations across each sample type. (C) conventional, (O) organic. A dash indicates no detection.

| Fungicide group | Resistance associated gene | Genotype | Raspberry | Blackberry | Blueberry (C) | Blueberry (O) | Strawberry (C) | Strawberry (O) | Grapes | Transplants | Total | Reference |
|---|---|---|---|---|---|---|---|---|---|---|---|---|
| 1 | *β-tubulin* | E198A | 1 | - | - | - | 2 | 3 | 1 | - | 7 | Yarden and Katan 1993 |
| 2 | *Bos1* | I365S | - | - | 1 | 1 | 7 | 1 | 6 | 1 | 17 | Oshima et al. 2002 |
|  |  | I365N | 2 | - | 2 | - | 12 | 2 | 1 | - | 18 | Oshima et al. 2002 |
|  |  | I365S + Q369P | - | - | - | - | 1 | - | - | - | 1 | Cui et al. 2004 |
|  |  | F127S + I365N | - | - | - | - | - | - | 1 | - | 1 | Ren et al. 2016, This study |
|  |  | Q369P + N373S | - | - | 1 | - | 4 | 1 | - | - | 6 | Cui et al. 2004*,* Oshima et al. 2002 |
| 7 | *SdhB, SdhC, SdhD* | *SdhB*-P225F | - | - | - | - | - | - | 1 | - | 1 | Stammler et al. 2008 |
|  |  | *SdhB*-H272R | 1<sup>a</sup>, 2 | 2<sup>a</sup> | 1<sup>a</sup> | - | 3<sup>a</sup>, 1 | 2<sup>a</sup> | 7<sup>a</sup> | 1<sup>a</sup> | 20 | Stammler et al. 2008. |
|  |  | *SdhB*-H272Y | 1<sup>b</sup> | 1 | - | - | 6<sup>a</sup>, 2 | 1<sup>a</sup> | 8<sup>a</sup> | - | 19 | Stammler et al. 2008 |
|  |  | *SdhC*-P80H | - | - | - | - | 3 | - | 1 | - | 4 | Kleemann and Mehl 2017 |
|  |  | *SdhC*-G85A-I93V-M158V-V168I | - | - | 2 | - | 3 | - | - | - | 5 | Amiri et al. 2020 |
|  |  | *SdhB*-N230I + *SdhD*-V9A | - | - | - | - | 1 | - | - | - | 1 | Leroux et al. 2010, Liu et al. 2022 |
|  |  | *SdhB*-H272R + *SdhC*-G85A-I93V-M158V-V168I | - | 1 | - | - | - | - | - | - | 1 | Amiri et al. 2020. |
|  |  | *SdhB*-H272R + *SdhC*-G85A-I93V-M158V-V168I + *SdhD*-V9A | - | - | 1 | - | - | - | - | - | 1 | Stammler et al. 2008.*,* Amiri et al. 2020.*,* Liu *et al.* 2022 |
| 9 | *Pos5* | L412F | 1 | 2 | 1 | - | 14 | 5 | 10 | - | 33 | Mosbach et al. 2017 |
|  |  | H186Y + L412F | - | - | - | - | 1 | - | - | - | 1 | This study |
|  | *Mdl1* | S29P + S466R + K790R | - | - | - | - | - | - | 1 | - | 1 | Fan et al. 2023 |
| 11 | *CytB* | G143A | 2 | 5 | 2 | 1 | 21 | 4 | 22 | 3 | 60 | Banno et al. 2009 |
| 12<sup>b</sup> | *Mrr1* | A296T | - | - | - | - | 1 | - | - | - | 1 | Fernández-Ortuño et al. 2015 |
|  |  | A33T-D354Y-I443L-G702N | - | - | - | - | - | - | 4 | - | 4 | Li, et al. 2022, Fernández-Ortuño et al. 2015 |
|  |  | N164T-P258S-V287S-V392I-M432T-C511S-G602S-R634K-S684P-G702S-C744G | - | - | - | - | - | - | 1 | - | 1 | Li et al. 2022*,* Fernández-Ortuño et al. 2015 |
| 17 | *Erg27* | F412I | - | - | - | - | 1 | - | - | - | 1 | Albertini and Leroux 2004 |
|  |  | F412C | - | - | - | - | 1 | - | - | - | 1 | Grabke et al. 2013 |
|  |  | F412S | 2 | - | 3 | 1 | 16 | 4 | 4 | - | 30 | Fillinger et al. 2008 |

<sup>a</sup> Tested for *SdhB* only.
<sup>b</sup> Isolates with haplotypes associated with *AtrB* overexpression in previous studies are described here. Other changes in these isolates and haplotypes identified in this study are shown in Table S4.

### 3.4 Pydiflumetofen is the most effective of the SDHIs tested at controlling WT and mutant strains

EC_50_ values were calculated for a subpopulation of 16 isolates against boscalid, penthiopyrad fluopyram, isofetamid, and pydiflumetofen. With respect to WT strains, isofetamid and pydiflumetofen were more effective than all other fungicides tested (Fig, 5, Table 3). For all fungicides, except fluopyram, the H1 (*SdhC*-G85A-I93V-M158V-V168I) genotype was as sensitive or more sensitive than the WT (Fig. 5, Table 3). Pydiflumetofen was the most effective fungicide against all WT and mutant strains, with RFs of <1 (Fig. 5, Table 3).

**Table 3.** Mean resistance factors calculated relative to the mean EC_50_ value for WT strains against boscalid. boscalid (Bos), fluopyram (Flu), pydiflumetofen (Pyd), isofetamid (Iso) and penthiopyrad (Pen). H1: *SdhC*-G85A-I93V-M158V-V168I.

| Genotype | no. of strains | Bos | Pent | Flu | Iso | Pyd |
|---|---|---|---|---|---|---|
| WT | 6 | 1.0 | 3.5 | 2.3 | 0.7 | 0.2 |
| C-H1 | 5 | 1.1 | 1.0 | 3.6 | 1.2 | 0.1 |
| B-P225F | 1 | 8.9 | 9.0 | 8.0 | 4.0 | 0.3 |
| C-P80H | 4 | 11.5 | 12.8 | 7.6 | 3.7 | 0.3 |

## 4 DISCUSSION

This study provides the first comprehensive, cross-system assessment of fungicide resistance in *Botrytis* spp. associated with Australian small fruit production, encompassing both conventionally and organically managed crops as well as strawberry transplant material. The results reveal widespread resistance across multiple chemical classes, with particularly high resistance frequencies observed in isolates derived from conventionally managed strawberry. Across the entire collection, multi-resistance was the dominant phenotype, indicating that current *B. cinerea* populations in these systems are under strong and sustained fungicide selection pressure. These findings underscore the urgent need for integrated disease management strategies and resistance monitoring to safeguard crop health and productivity. Sample availability favoured conventionally managed strawberry crops, enabling meaningful frequency comparisons with previous strawberry-focused studies. However, due to the limited number of isolates obtained from other host species and organic production systems, resistance frequencies in these groups should be interpreted with caution.

In our study, iprodione, pyrimethanil, azoxystrobin and fenhexamid resistance frequencies were very high in strawberry under conventional management (90 – 96%) (Fig. 2A). To the best of our knowledge, frequencies were similar or higher when compared to other conventional strawberry reports where sampling was undertaken before and after the sampling in this study (Fig. 4). The high resistance frequencies detected in this study are likely driven by the intensity and frequency of fungicide applications. The high azoxystrobin resistance frequency found in strawberry is a potential consequence of previous historical applications and/or long term off-target selection of resistance due to the application of QoI fungicides for the control of powdery mildew (*Podosphaera aphanis)* in strawberry (Scott Paton, pers. comm.).

**Figure 4.**
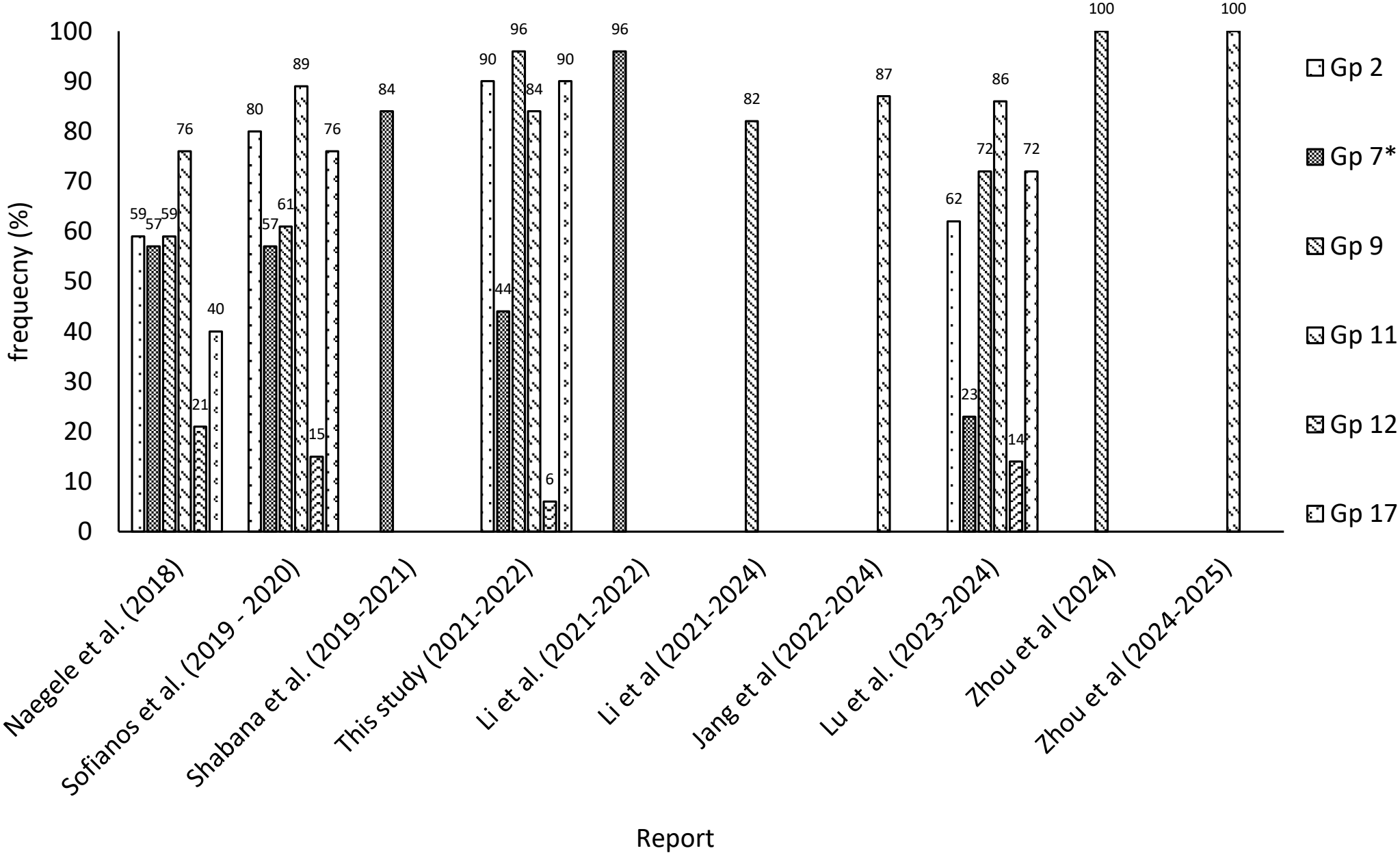
Frequency data from FRAC Gp 2, 7, 9, 11, 12, and 17 from strawberry reports where sampling was undertaken between 2018 – 2025. *Boscalid only.

**Figure 5.**
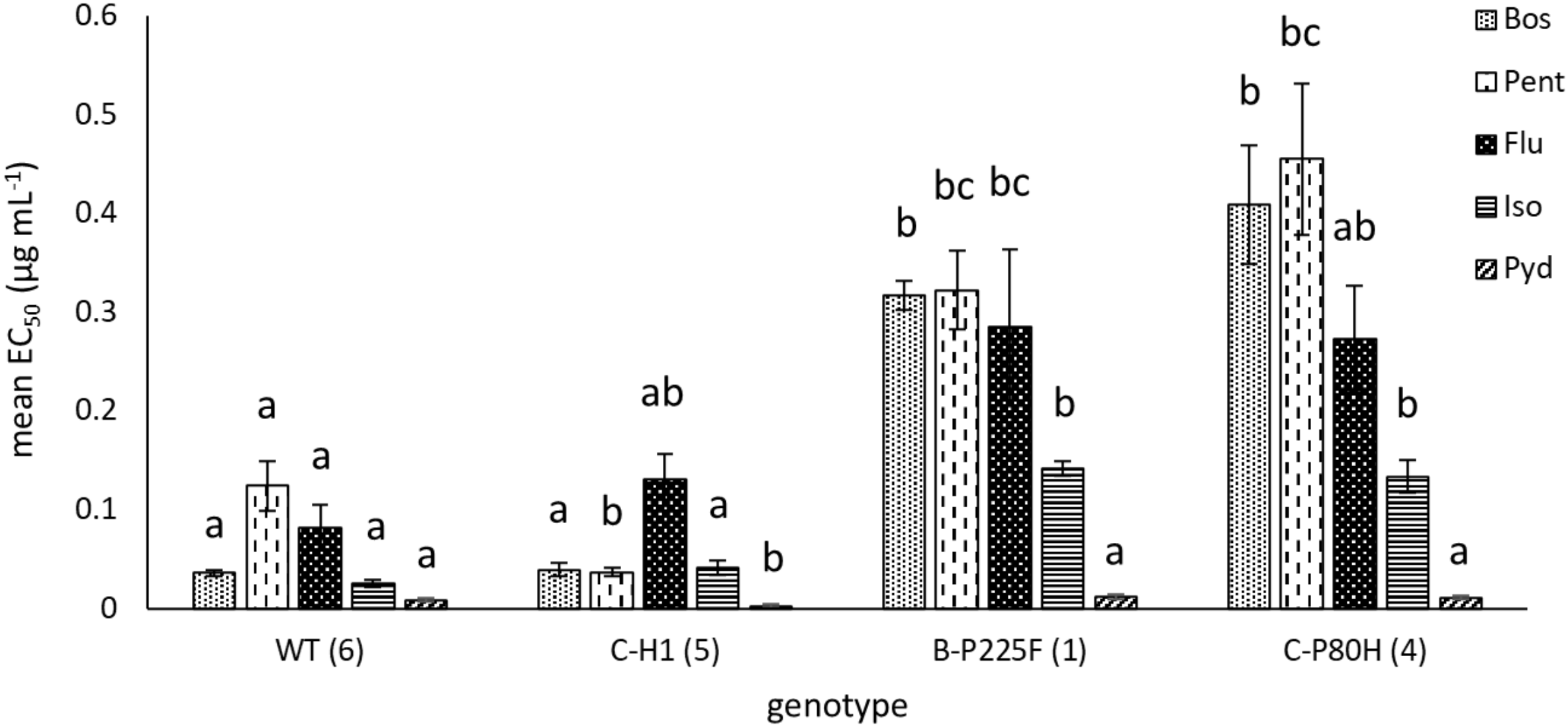
Mean sensitivity to boscalid (Bos), penthiopyrad (Pen) fluopyram (Flu), isofetamid (Iso) and pydiflumetofen (Pyd), and for each genotype across isolates. B: *SdhB*, C: *SdhC*; H1: *SdhC*-G85A-I93V-M158V-V168I. Parentheses indicate number of isolates within each genotype. Columns with the same letter indicate no significant difference between means according to Mann-Whitney *U*-test (*P* = 0.05) when comparing each genotype within each fungicide.

Albeit lower than in previous reports, the frequency of carbendazim resistance found in this study was relatively high (30%) considering that this compound has been deregistered for the control of *B. cinerea* in Australia for at least ten years (Fig. 1) (Scott Paton, pers. comm.). The levels of carbendazim resistance found aligns with the “selection by association” theory in which resistance to one fungicide can be maintained by the selection exerted by another fungicide in multi-resistant isolates (Hu et al., 2016; W. S. Weber & Entrop, 2016)

In the case of fludioxonil, resistance was low (6%) compared to other reports (Fig. 2 and Fig. 4) (Cosseboom et al., 2019; Hu et al., 2018; Makris et al., 2022; Naegele et al., 2022; Sang et al., 2018). The availability of fludioxonil only in mixture with cyprodinil, which has a different mode of action, combined with potential fitness costs associated with fludioxonil resistance, may have contributed to maintaining low frequencies of resistance to this fungicide (Billard et al., 2011; Cosseboom et al., 2019; Li, Fernández-Ortuño, et al., 2014; Ren et al., 2016; Saito et al., 2014; Zhao et al., 2010). Several reports have described *B. cinerea* field isolates highly resistant to fludioxonil (Latorre & Torres, 2012; Ren et al., 2016; Sang et al., 2018; Zhou et al., 2020). In this study, only isolate Bc-1489, was found to be highly resistant to fludioxonil. Fludioxonil resistance in this isolate is unlikely to be the result of spontaneous laboratory mutation as all replicates and re-isolation replicates exhibited high resistance, suggesting that this isolate could have developed in the field. Given its poor sporulation capacity (Fig. S2), Bc-1489 would likely be outcompeted by normal sporulating fludioxonil sensitive or low resistant MDR1 isolates. Finally, resistance frequencies observed for boscalid (44%) fell within the range of previous reports (24 – 98%) (Fig. 1 and 4). It remains to be seen whether fitness costs associated with resistance could have an impact on group 7 resistance frequencies, as other reports have suggested the presence or absence of fitness costs in this case (Amiri et al., 2014; Amiri et al., 2020; Lalève et al., 2014; Liu et al., 2022; Veloukas et al., 2014).

Resistance frequencies were consistently higher in isolates originating from conventionally managed crops compared with those from organic systems. This trend is most likely a consequence of intensive *Botrytis* management in conventional production, where repeated use of single-site fungicides imposes strong directional selection. In contrast, isolates from organically managed fruit and transplant material displayed generally lower resistance frequencies, although resistance was still present across all chemical groups, with high overall frequencies (35 – 69%) for groups 2, 9, 11 and 17 (Fig. 2). However, the small sample size (*n* = 26) covering only three sources in WA could be influencing frequency estimates (Table 1). Resistance in isolates from organic strawberry has been documented before (Baggio et al., 2018; Cosseboom et al., 2019; Makris et al., 2022). The detection of resistance in organic production systems, suggests a potential introduction from external sources. The most plausible explanations include i) wind dispersal of resistant conidia from nearby conventional production farms, ii) the physical transfer of resistant conidia to organic fruit as a result of handling, iii) persistence of resistant populations following historical fungicide exposure, and vi) introduction of resistant isolates via nursery stock exposed to single site fungicides (Fitt et al., 1985; Oliveira et al., 2017). Among these, the contribution of strawberry transplants to the dispersal of resistance is particularly important, as all *B. fragariae* isolates and one *B. cinerea* isolate with resistance to groups 1, 2 and 7 originated from transplant material, supporting the hypothesis that nurseries play a central role in the regional dissemination of resistance. *B. cinerea* isolates with multi-resistance to group 2, 7, 9, 12 and 17 fungicides have been recovered from transplants before (Nielsen et al., 2022; Oliveira et al., 2017; Zuniga et al., 2020).

The high prevalence of multi-resistance found in this study (97%), is in line with previous reports in conventional strawberries (Fig. 3 and Table S3) (Cosseboom et al., 2019; Makris et al., 2022; Naegele et al., 2022; Nielsen et al., 2021; Nielsen et al., 2022). The most common resistance profiles comprised combinations of groups 2, 9, 11, and 17, reflecting the intensive and recurrent use of these chemistries in *Botrytis* management programmes. Weekly applications of the same fungicide group in blackberry and strawberry appears to have resulted in the selection of multi-resistant *B. cinerea* strains in North and South Caroline, U.S.A (Li, Fernandez-Ortuno, et al., 2014b). The high frequency of multi-resistance strongly supports the role of cumulative selection pressure arising from the sequential or combined use of fungicides with different modes of action (De Miccolis Angelini et al., 2014). Together, these observations indicate that resistance management strategies based solely on chemical rotation may be insufficient once multi-resistance becomes widespread.

At the molecular level, resistance in this study was predominantly associated with well-characterised target-site mutations in *B. cinerea*. In this context, high frequencies of mutations G143A (*Cytb*), H272R/Y (*SdhB*), L412F (*Pos5*), F412S (*Erg27*) and I365S/N (*Bos1*) were consistent with their established roles in conferring resistance to QoI, SDHI, AP, KRI and DC fungicides, respectively (Table 2). The identification of multiple haplotypes primarily within the target genes *Bos1* and *SdhB/C/D* further highlights the genetic diversity underlying resistance phenotypes in these populations. An example of this diversity can be found in the *Sdh* haplotypes *sdhB*-H272R + *SdhC*-G85A-I93V-M158V-V168I + *SdhD* V9A and *SdhB*-N230I + *SdhD*-V9A, which have been previously linked to moderate to high levels of resistance to SDHI fungicides (Amiri et al., 2020; Kleemann & Mehl, 2017; Leroux et al., 2010; Liu et al., 2022; Stammler et al., 2008). The detection of three *Mrr1* haplotypes suggests that non-target site mechanisms also contribute to the multi-resistant phenotype observed in this study (Table 2, Table S3). These haplotypes have been previously associated with MDR1 phenotypes involving *AtrB* overexpression in *B. cinerea* isolates from blackberry and strawberry (Fernández-Ortuño et al., 2015; Li, Fernandez-Ortuno, et al., 2014a). While most mutations identified have been reported previously, the detection of less characterised or potentially novel variants, such as H186Y in *Pos5* and G620A in *Mrr1*, warrants further investigation to determine their contribution to resistance. The presence of such mutations, particularly when occurring in combination with established resistance alleles, raises the possibility of additive or synergistic effects on fungicide sensitivity. This is especially relevant in the context of multi-resistant isolates, where complex genotypic backgrounds may influence both resistance level and the associated fitness costs. Pydiflumetofen was the most effective SDHI on the sensitivity of WT strains when compared to other SDHIs tested and the chemical also had the same effect on WT and mutant strains (Table 3). These attributes may allow this fungicide to have field control on mutants already present in the population which were likely originally selected from the application of earlier registered SDHIs, e.g. boscalid, penthiopyrad and fluopyram. However, selection pressure from more recently registered SDHIs (pydiflumetofen and isofetamid) may now select for alternate haplotypes resistant to these compounds.

The epidemiological implications of the findings presented in this study are substantial. The high prevalence of resistance, combined with the widespread occurrence of multi-resistant phenotypes and the potential for long-distance dispersal via transplants, suggests that resistance management in small fruit production must be approached at both local and regional scales. Reliance on chemical control alone is unlikely to provide sustainable disease management under these conditions. Instead, integrated strategies that combine fungicide rotation with non-chemical approaches, such as canopy management, optimisation of spray timing, and the use of resistant cultivars where available, will be required to mitigate further resistance development. However, the high prevalence of multi-resistance within *B. cinerea* populations means that temporary withdrawal of individual fungicides may not result in a rapid reversion to sensitivity. Continued monitoring of resistance frequencies following changes to spray programmes will therefore be essential to evaluate the effectiveness of management interventions and inform future decision-making.

In conclusion, this study demonstrates that fungicide resistance in *B. cinerea* is widespread and well established in Australian small fruit production systems, with multi-resistance now representing the predominant population phenotype. The convergence of high resistance frequencies, diverse resistance mechanisms, and effective dispersal pathways presents a significant challenge for disease management. Addressing this issue will require coordinated efforts to reduce selection pressure, improve resistance monitoring, and implement integrated disease management strategies tailored to regional production systems.

