## supplementary material for "High prevalence of fungicide resistance in *Botrytis cinerea* isolated from Australian small fruits"

### Supplementary Figures and Tables:

**Fig. S1**. Alignment of G3PDH and RPB2 sequences from *B. fragariae* isolates (Bf-2232, Bf-2249, Bf-2252) to reference sequences.

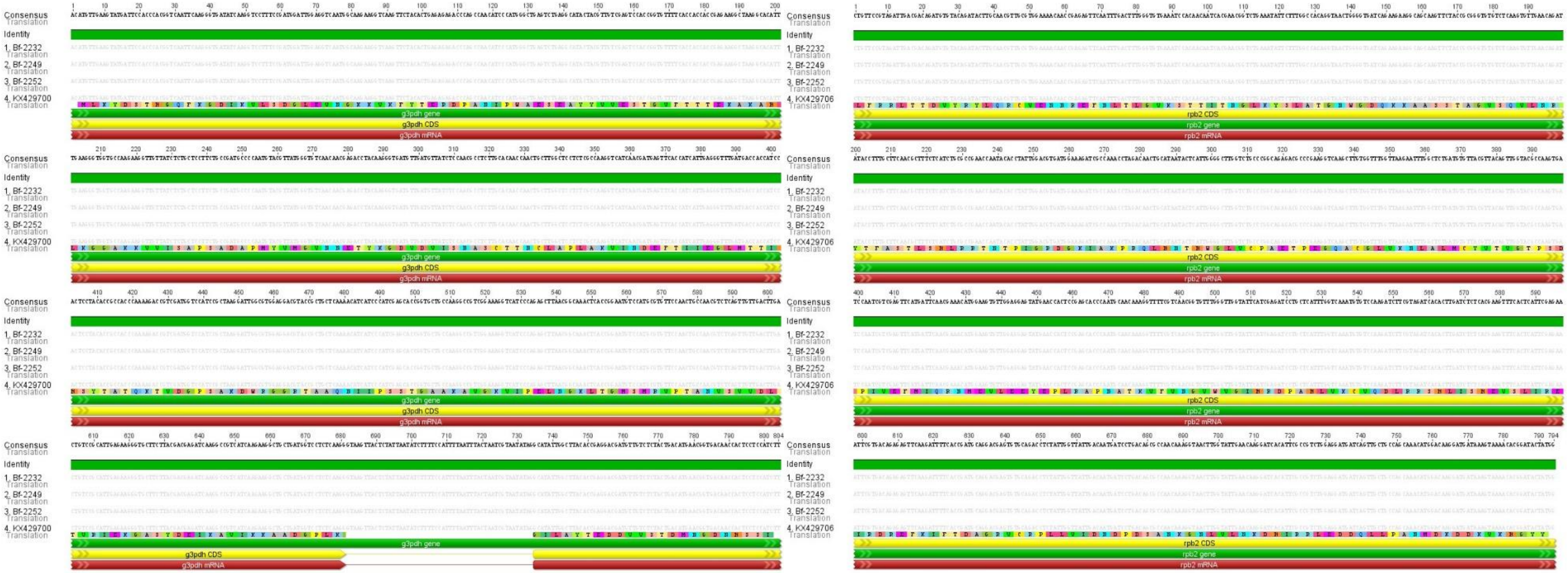

**Fig S2.** Growth of MDR1 isolate Bc-279 (A) and Bc-1489 (B) on YSSA media amended with 0.1 µg/mL fludioxonil. Bc-1489 growing on PDA under exposure to black light exhibiting sectoring (C).

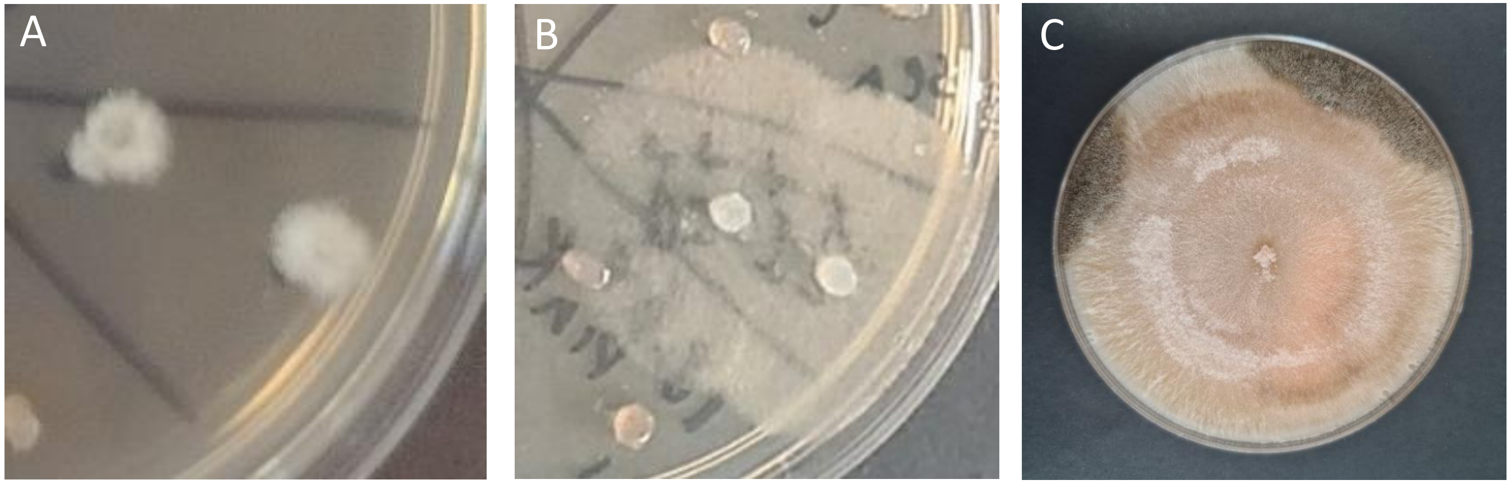

**Table S1:** List of primers, annealing temperatures and extension times used for genetic characterisation of isolates in this study.

| Primer name | Primer sequence (5'-3') | Gene | Primer purpose | Annealing temperature (°C) | Reference |
| --- | --- | --- | --- | --- | --- |
| cytb 2408F | TCGTCGGCCATATAAAAGGT | *CytB* | PCR/sequencing | 58 | Harper et al 2022 |
| cytb 4832R | CCATCTCCATCCACCATACC | *CytB* | PCR/sequencing | | Harper et al 2022 |
| sdhB 1F | AGCAGTTTCGCCTTCTCC | *SdhB* | PCR/sequencing | 58 | Harper et al 2022 |
| sdhB R | TAGCAATAACCGCCCAAAAC | *SdhB* | PCR/sequencing | | Harper et al 2022 |
| sdhB F | AAGGTATCTGCGGCAGTTGTG | *SdhB* | Sequencing | | Harper et al 2022 |
| sdhB 1R | TAGCGTCTCTTGGAATG | *SdhB* | Sequencing | | Harper et al 2022 |
| sdhD 1F | GCCAATCAAATCCGTTCC | *SdhD* | PCR/sequencing | 60 | Harper et al 2022 |
| sdhD 1R | AATGCAATAGGGCAGAGGC | *SdhD* | PCR/sequencing | | Harper et al 2022 |
| sdhD 1F2 | CTTTGATGACCTTGCACG | *SdhD* | PCR/sequencing | 58 | This study (CP009809) |
| sdhD 1R3 | ATAAAGGCCACGAGAACC | *SdhD* | PCR/sequencing | | This study (CP009809) |
| sdhC C1 | ATCACGTGCCAGATTTCCTT | *SdhC* | PCR/sequencing | 55 | Amiri et al 2020 |
| sdhC C5 | AGGTGGGATCTTGGGGTTAT | *SdhC* | PCR/sequencing | | Amiri et al 2020 |
| sdhC F2 | AACCGATACCTTCCGCATCA | *SdhC* | Sequencing | | Amiri et al 2020 |
| sdhC R2 | CCCCTCCCAACCTTAACCTA | *SdhC* | Sequencing | | Amiri et al 2020 |
| erg27 2F | TTCTTCCACAGGTATTCCTCCGATT | *Erg27* | PCR/sequencing | 60 | Harper et al 2022 |
| erg27 1R | CATCACCATTATTCTGACC | *Erg27* | PCR/sequencing | | Harper et al 2022 |
| erg27 F | GGATGGGGATTGAGCGGA | *Erg27* | PCR/sequencing | 58 | Harper et al 2022 |
| erg27 R | TGCGAGAACGTAATGTCCGAAAAC | *Erg27* | PCR/sequencing | | This study (AY220532) |
| os1 F | TGGCCGGTGTACATGCTC | *Bos1* | PCR/sequencing/CAPS | 58 | Harper et al 2022 |

| | | | | | |
|---|---|---|---|---|---|
| os1 R | GGCGACAGCGGTGGTAAC | *Bos1* | PCR/sequencing/CAPS | | Harper et al 2022 |
| cyp51 1F2 | GTACACCACCTTTTCGTG | *Cyp51* | PCR/sequencing | 58 | Harper et al 2022 |
| cyp51 1R2 | TTCTATGAGCATCGAACC | *Cyp51* | PCR/sequencing | | Harper et al 2022 |
| cyp51 2F | AATGGAGGTGGAAAACTTTATGAA | *Cyp51* | sequencing | | Harper et al 2022 |
| cyp51 2R | GTTTGGACAAATCCTCATACTTGAG | *Cyp51* | sequencing | | Harper et al 2022 |
| cyp51 3R | AATTTTCATGAACTATTGCA | *Cyp51* | sequencing | | Harper et al 2022 |
| cyp51 3F | TCTACCAAGAACAAATCCAAGTCTT | *Cyp51* | sequencing | | Harper et al 2022 |
| pos5 1F2 | CATGGTGGAATCGTATGC | *Pos5* | PCR/sequencing | 57 | This study |
| pos5 6R | GTCACGTTGTTCCATTTGG | *Pos5* | PCR/sequencing | | Harper et al 2022 |
| pos5 2F | GTACTCTAGGGTTCTTGG | *Pos5* | sequencing | 58 | Harper et al 2022 |
| pos5 3R | GTTTGGATGTGAGGATGC | *Pos5* | sequencing | | Harper et al 2022 |
| pos5 4F | CAAGAGGTATGTTTCCGC | *Pos5* | sequencing | | Harper et al 2022 |
| pos5 5R | AAATAGCAGGGTTTCTGGG | *Pos5* | sequencing | 58 | Harper et al 2022 |
| mrr1_TF1-1 | CCAATCATTCCCAATCATTCA | *Mrr1* | PCR/sequencing | 58 | Kretchmer *et al*.[29] |
| mrr1_TF1-4 | GGATAGGGTATTGCGTAGATCG | *Mrr1* | PCR/sequencing | | Kretchmer *et al*.[29] |
| mrr int1F | CATCCAAGTATGACTCTCC | *Mrr1* | sequencing | | Harper et al 2022 |
| mrr int1R | TTGTGCATAGTGACGACC | *Mrr1* | sequencing | | Harper et al 2022 |
| mrr int2F | AAGAGCAGATGATCAAAGG | *Mrr1* | sequencing | | Harper et al 2022 |
| mrr int2R | ACCAGCCATAACTTGAGCG | *Mrr1* | sequencing | | Harper et al 2022 |
| b-Tub 3F | GTAAAATCACAAATTCTTCTCGTACTT | *β-Tub* | sequencing | 58 | Harper et al 2022 |
| b-Tub 4R | CAAAATGGCAGAGCATGTCA | *β-Tub* | sequencing | | Harper et al 2022 |
| HSP60for+* | CAACAATTGAGATTTGCCCACAAG | *HSP60* | PCR/sequencing | 55 | Staats et al 2005 |

| | | | | | |
|---|---|---|---|---|---|
| HSP60rev+* | GATGGATCCAGTGGTACCGAGCAT | *HSP60* | PCR/sequencing | | Staats et al 2005 |
| G3PDHfor+* | ATTGACATCGTCGCTGTCAACGA | *G3PDH* | PCR/sequencing | 64 | Staats et al 2005 |
| G3PDHrev+* | ACCCCACTCGTTGTCGTACCA | *G3PDH* | PCR/sequencing | | Staats et al 2005 |
| RPB2for+* | GATGATCGTGATCATTTCGG | *RPB2* | PCR/sequencing | 55 | Staats et al 2005 |
| RPB2rev+* | CCCATAGCTTGCTTACCCAT | *RPB2* | PCR/sequencing | | Staats et al 2005 |

*M13F or M13R sequences were removed from the primer

**Table S2.** Fungicide concentrations used in a microtiter assay to calculate $EC_{50}$ values

| Fungicide | Ranges ($\mu g\ mL^{-1}$) |
|---|---|
| Boscalid | 0, 0.02, 0.03, 0.04, 0.05, 0.075, 0.1, 1; 0, 0.05, 0.1, 0.2, 0.4, 0.6, 0.8, 1; 0, 0.5, 1, 2, 3, 5, 7, 10 |
| Fluopyram | 0.01, 0.035, 0.07, 0.15, 0.3, 0.6, 1.25, 2.5, 5, 10, 20; 0.0025, 0.005, 0.01, 0.02, 0.035, 0.07, 0.11, 0.15, 0.3, 0.6, 1.25 |
| Pydiflumetofen | 0.002, 0.004, 0.008, 0.016, 0.032, 0.064, 0.125, 0.25, 0.5, 1, 2; 0.0005, 0.001, 0.002, 0.003, 0.004, 0.006, 0.008, 0.016, 0.032, 0.125, 0.25 |
| Isofetamid | 0.005, 0.01, 0.035, 0.07, 0.15, 0.3, 0.6, 1.25, 2.5, 5, 10; 0.005 0.01, 0.022, 0.035, 0.052, 0.07, 0.11, 0.15, 0.3, 0.06, 1.25 |
| Penthiopyrad | 0.01, 0.035, 0.07, 0.15, 0.3, 0.6, 1.25, 2.5, 5, 10, 20; 0.01, 0.035, 0.07, 0.15, 0.22, 0.3, 0.45, 0.6, 1.25, 2.5, 5 |

**Table S3** Frequency of phenotypes characterised across each host type. **B. fragariae* isolates (n=8)

| | Raspberry | Blackberry | Blueberry conventional | Blueberry organic | Strawberry conventional | Strawberry organic | Strawberry runners | Grapes | Total |
|---|---|---|---|---|---|---|---|---|---|
| **Number of isolates tested** | 11 | 9 | 18 | 14 | 202 | 26 | 27 | 67 | 374 |
| **Sensitive** | 0 | 0 | 5 | 12 | 2 | 8 | 17* | 0 | 44 |
| $\mathbf{Azo^R}$ | 0 | 0 | 0 | 0 | 0 | 5 | 5 | 0 | 10 |
| $\mathbf{Bos^R}$ | 0 | 0 | 3 | 0 | 0 | 0 | 0 | 0 | 3 |
| $\mathbf{Flu^R}$ | 1 | 0 | 0 | 0 | 0 | 0 | 0 | 0 | 1 |
| $\mathbf{Pyr^R}$ | 1 | 0 | 0 | 0 | 2 | 0 | 0 | 0 | 3 |
| $\mathbf{Teb^R}$ | 0 | 0 | 0 | 0 | 2 | 0 | 0 | 0 | 2 |
| $\mathbf{Azo^R\ Bos^R}$ | 1 | 0 | 0 | 0 | 0 | 0 | 0 | 0 | 1 |
| $\mathbf{Azo^R\ Pyr^R}$ | 0 | 0 | 0 | 0 | 1 | 0 | 0 | 0 | 1 |
| $\mathbf{Azo^R\ Teb^R}$ | 0 | 0 | 0 | 0 | 0 | 0 | 4 | 0 | 4 |
| $\mathbf{Pyr^R\ Teb^R}$ | 0 | 0 | 0 | 0 | 1 | 0 | 0 | 0 | 1 |
| $\mathbf{Azo^R\ Fen^R\ Ipr^R}$ | 0 | 0 | 0 | 0 | 2 | 0 | 0 | 0 | 2 |
| $\mathbf{Azo^R\ Fen^R\ Pyr^R}$ | 0 | 0 | 0 | 0 | 4 | 1 | 0 | 0 | 5 |
| $\mathbf{Azo^R\ Ipr^R\ Pyr^R}$ | 0 | 0 | 1 | 0 | 1 | 2 | 0 | 0 | 4 |
| $\mathbf{Azo^R\ Pyr^R\ Teb^R}$ | 0 | 0 | 0 | 0 | 1 | 0 | 0 | 0 | 1 |
| $\mathbf{Fen^R\ Ipr^R\ Pyr^R}$ | 0 | 0 | 0 | 0 | 1 | 0 | 0 | 0 | 1 |
| $\mathbf{Azo^R\ Bos^R\ Car^R\ Ipr^R}$ | 0 | 0 | 0 | 0 | 0 | 1 | 1 | 0 | 2 |
| $\mathbf{Azo^R\ Bos^R\ Car^R\ Pyr^R}$ | 0 | 0 | 0 | 0 | 0 | 1 | 0 | 3 | 4 |
| $\mathbf{Azo^R\ Bos^R\ Fen^R\ Pyr^R}$ | 0 | 0 | 0 | 0 | 0 | 0 | 0 | 1 | 1 |
| $\mathbf{Azo^R\ Bos^R\ Ipr^R\ Pyr^R}$ | 4 | 1 | 1 | 0 | 6 | 0 | 0 | 0 | 12 |
| $\mathbf{Azo^R\ Car^R\ Fen^R\ Ipr^R}$ | 0 | 0 | 0 | 0 | 0 | 0 | 0 | 1 | 1 |
| $\mathbf{Azo^R\ Car^R\ Fen^R\ Pyr^R}$ | 0 | 0 | 0 | 0 | 2 | 0 | 0 | 0 | 2 |
| $\mathbf{Azo^R\ Car^R\ Ipr^R\ Pyr^R}$ | 0 | 0 | 0 | 0 | 1 | 0 | 0 | 0 | 1 |
| $\mathbf{Azo^R\ Fen^R\ Ipr^R\ Pyr^R}$ | 0 | 1 | 2 | 1 | 77 | 4 | 0 | 7 | 92 |
| $\mathbf{Azo^R\ Ipr^R\ Pyr^R\ Teb^R}$ | 0 | 0 | 0 | 0 | 1 | 0 | 0 | 0 | 1 |
| $\mathbf{Bos^R\ Car^R\ Fen^R\ Pyr^R}$ | 0 | 0 | 0 | 0 | 0 | 0 | 0 | 1 | 1 |
| $\mathbf{Bos^R\ Fen^R\ Flu^R\ Pyr^R}$ | 0 | 0 | 0 | 0 | 1 | 0 | 0 | 0 | 1 |
| $\mathbf{Azo^R\ Bos^R\ Fen^R\ Ipr^R\ Pyr^R}$ | 0 | 5 | 1 | 0 | 31 | 1 | 0 | 3 | 41 |
| $\mathbf{Azo^R\ Bos^R\ Flu^R\ Ipr^R\ Pyr^R}$ | 0 | 0 | 1 | 0 | 0 | 0 | 0 | 0 | 1 |
| $\mathbf{Azo^R\ Bos^R\ Car^R\ Fen^R\ Ipr^R}$ | 0 | 0 | 0 | 0 | 1 | 0 | 0 | 0 | 1 |

| | | | | | | | | | |
|---|---|---|---|---|---|---|---|---|---|
| **$Azo^R$ $Bos^R$ $Car^R$ $Ipr^R$ $Pyr^R$** | 0 | 1 | 0 | 0 | 2 | 0 | 0 | 2 | 5 |
| **$Azo^R$ $Bos^R$ $Car^R$ $Fen^R$ $Pyr^R$** | 0 | 0 | 0 | 0 | 2 | 0 | 0 | 16 | 18 |
| **$Azo^R$ $Bos^R$ $Fen^R$ $Pyr^R$ $Teb^R$** | 0 | 0 | 0 | 0 | 2 | 0 | 0 | 0 | 2 |
| **$Azo^R$ $Car^R$ $Fen^R$ $Flu^R$ $Pyr^R$** | 0 | 0 | 0 | 0 | 0 | 0 | 0 | 1 | 1 |
| **$Azo^R$ $Car^R$ $Fen^R$ $Ipr^R$ $Pyr^R$** | 1 | 0 | 0 | 0 | 11 | 1 | 0 | 1 | 14 |
| **$Azo^R$ $Fen^R$ $Flu^R$ $Ipr^R$ $Pyr^R$** | 0 | 0 | 2 | 0 | 1 | 1 | 0 | 1 | 5 |
| **$Azo^R$ $Fen^R$ $Ipr^R$ $Pyr^R$ $Teb^R$** | 0 | 0 | 0 | 0 | 1 | 0 | 0 | 0 | 1 |
| **$Bos^R$ $Car^R$ $Fen^R$ $Ipr^R$ $Teb^R$** | 0 | 0 | 0 | 0 | 1 | 0 | 0 | 0 | 1 |
| **$Azo^R$ $Bos^R$ $Car^R$ $Fen^R$ $Ipr^R$ $Pyr^R$** | 3 | 0 | 0 | 0 | 31 | 0 | 0 | 24 | 58 |
| **$Azo^R$ $Bos^R$ $Car^R$ $Flu^R$ $Ipr^R$ $Pyr^R$** | 0 | 0 | 0 | 0 | 1 | 0 | 0 | 0 | 1 |
| **$Azo^R$ $Bos^R$ $Fen^R$ $Flu^R$ $Ipr^R$ $Pyr^R$** | 0 | 0 | 2 | 0 | 1 | 0 | 0 | 1 | 4 |
| **$Azo^R$ $Bos^R$ $Fen^R$ $Ipr^R$ $Pyr^R$ $Teb^R$** | 0 | 0 | 0 | 0 | 2 | 0 | 0 | 0 | 2 |
| **$Azo^R$ $Car^R$ $Fen^R$ $Flu^R$ $Ipr^R$ $Pyr^R$** | 0 | 0 | 0 | 0 | 1 | 0 | 0 | 0 | 1 |
| **$Azo^R$ $Fen^R$ $Flu^R$ $Ipr^R$ $Pyr^R$ $Teb^R$** | 0 | 0 | 0 | 0 | 1 | 0 | 0 | 0 | 1 |
| **$Azo^R$ $Bos^R$ $Car^R$ $Fen^R$ $Flu^R$ $Ipr^R$ $Pyr^R$** | 0 | 1 | 0 | 0 | 7 | 0 | 0 | 5 | 13 |
| **$Azo^R$ $Bos^R$ $Car^R$ $Fen^R$ $Ipr^R$ $Pyr^R$ $Teb^R$** | 0 | 0 | 0 | 0 | 1 | 0 | 0 | 0 | 1 |
| **$Azo^R$ $Bos^R$ $Car^R$ $Ipr^R$ $Fen^R$ $Flu^R$ $Pyr^R$ $Teb^R$** | 0 | 0 | 0 | 1 | 0 | 1 | 0 | 0 | 2 |
| **Resistance frequency (%)** | 11 (100) | 9 (100) | 13 (72) | 2 (14) | 200 (99) | 18 (69) | 10 (37) | 67 (100) | 330 (88) |

**Table S4.** Genbank accession table

| Isolate | Host | Species | *CytB*[a] | *SdhB*[a] | *SdhC*[a] | *SdhD*[a] | *Erg27*[a] | *Mrr1*[a] | *Bos1*[a] | *Mdl1*[a] | *Pos5*[a] | *Cyp51*[a] | β-*tub* | *G3PDH* | *RPB2* |
|---|---|---|---|---|---|---|---|---|---|---|---|---|---|---|---|
| Bc-1223 | *Rubus fruticosus* | *B. cinerea* | PZ336876 | PZ319072 | | | | | | | PZ324923 | | | | |
| Bc-1224 | *Rubus fruticosus* | *B. cinerea* | PZ336877 | | | | | | | | | | | | |
| Bc-1225 | *Rubus fruticosus* | *B. cinerea* | PZ336878 | | | | | | | | PZ324924 | | | | |
| Bc-1226 | *Rubus fruticosus* | *B. cinerea* | PZ336879 | | | | | | | | | | | | |
| Bc-1227 | *Rubus fruticosus* | *B. cinerea* | PZ336880 | PZ319073 | | | | | | | PZ324925 | | | | |
| Bc-1229 | *Fragaria x ananassa* | *B. cinerea* | | | | | | | | | | PZ319045 | | | |
| Bc-1232 | *Fragaria x ananassa* | *B. cinerea* | | PZ319074 | PZ858916 | PZ858940 | | | | | | | | | |
| Bc-1234 | *Fragaria x ananassa* | *B. cinerea* | PZ336881 | PZ319132 | | | | | | | | | | | |
| Bc-1235 | *Fragaria x ananassa* | *B. cinerea* | PZ336882 | PZ319075 | | | | | | | | | | | |
| Bc-1236 | *Fragaria x ananassa* | *B. cinerea* | PZ336883 | PZ319076 | | | | | PZ324880 | | PZ324926 | | | | |
| Bc-1237 | *Fragaria x ananassa* | *B. cinerea* | PZ336884 | | | | | | | | | | | | |
| Bc-1238 | *Fragaria x ananassa* | *B. cinerea* | PZ336885 | | | | | | PZ324881 | | PZ324927 | | | | |
| Bc-1239 | *Fragaria x ananassa* | *B. cinerea* | PZ336886 | PZ319077 | | | | | PZ324882 | | PZ324928 | | | | |
| Bc-1240 | *Fragaria x ananassa* | *B. cinerea* | PZ336887 | | | | | | | | | | | | |
| Bc-1241 | *Fragaria x ananassa* | *B. cinerea* | PZ336888 | | | | | | PZ324883 | | | | | | |
| Bc-1242 | *Fragaria x ananassa* | *B. cinerea* | PZ336889 | | | | | | | | | | | | |
| Bc-1243 | *Fragaria x ananassa* | *B. cinerea* | PZ336890 | | | | | | PZ324884 | | PZ324929 | | | | |
| Bc-1244 | *Fragaria x ananassa* | *B. cinerea* | PZ336891 | | | | | | PZ324885 | | | | | | |

| | | | | | | | | | | | | |
|---|---|---|---|---|---|---|---|---|---|---|---|---|
| Bc-1245 | *Fragaria x ananassa* | *B. cinerea* | | PZ319078 | | | | PZ319058 | | | PZ324930 | |
| Bc-1246 | *Fragaria x ananassa* | *B. cinerea* | PZ336892 | PZ319079 | | | | PZ319059 | | | PZ324931 | |
| Bc-1247 | *Fragaria x ananassa* | *B. cinerea* | PZ336893 | | | | | | | | | |
| Bc-1248 | *Fragaria x ananassa* | *B. cinerea* | PZ336894 | | | | | | | | | |
| Bc-1249 | *Fragaria x ananassa* | *B. cinerea* | PZ336895 | PZ319080 | | | | | | | PZ324932 | |
| Bc-1250 | *Fragaria x ananassa* | *B. cinerea* | PZ336896 | PZ319081 | | | | | | | | |
| Bc-1251 | *Fragaria x ananassa* | *B. cinerea* | PZ336897 | | | | | | | | | |
| Bc-1252 | *Fragaria x ananassa* | *B. cinerea* | PZ336898 | | | | | | | | PZ324933 | PZ319046 |
| Bc-1254 | *Vitus vinefera* | *B. cinerea* | PZ336899 | | | | | | | | | |
| Bc-1255 | *Vitus vinefera* | *B. cinerea* | PZ336900 | PZ319082 | | | | | PZ324886 | | PZ324934 | |
| Bc-1256 | *Vitus vinefera* | *B. cinerea* | PZ336901 | PZ319083 | | | | | | | | |
| Bc-1257 | *Vitus vinefera* | *B. cinerea* | PZ336902 | PZ319084 | | | | | | | | |
| Bc-1258 | *Vitus vinefera* | *B. cinerea* | PZ336903 | PZ319085 | | | | | | | | |
| Bc-1259 | *Vitus vinefera* | *B. cinerea* | PZ336904 | | | | | | | | PZ324935 | |
| Bc-1260 | *Vitus vinefera* | *B. cinerea* | PZ336905 | PZ319086 | | | | | | | | |
| Bc-1261 | *Vitus vinefera* | *B. cinerea* | PZ336906 | PZ319087 | | | | | PZ324887 | | PZ324936 | |
| Bc-1262 | *Vitus vinefera* | *B. cinerea* | PZ336907 | PZ319088 | | | | | | | PZ324937 | |
| Bc-1263 | *Vitus vinefera* | *B. cinerea* | PZ336908 | PZ319089 | | | | | | | PZ324938 | |
| Bc-1264 | *Vitus vinefera* | *B. cinerea* | PZ336909 | PZ319133 | | | | | | | PZ324939 | |
| Bc-1266 | *Vitus vinefera* | *B. cinerea* | PZ336910 | | | | | | | | PZ324940 | |
| Bc-1267 | *Vitus vinefera* | *B. cinerea* | PZ336911 | PZ319090 | | | | | PZ324888 | | | |

| | | | | | | | | | | | | | |
|---|---|---|---|---|---|---|---|---|---|---|---|---|---|
| Bc-1268 | *Vitus vinefera* | *B. cinerea* | PZ336912 | PZ319091 | | | | | | | | | |
| Bc-1269 | *Vitus vinefera* | *B. cinerea* | PZ336913 | PZ319092 | | | | | | | PZ324941 | | |
| Bc-1270 | *Vitus vinefera* | *B. cinerea* | PZ336914 | | | | PZ336844 | PZ319060 | PZ324889 | | PZ324942 | | |
| Bc-1271 | *Vitus vinefera* | *B. cinerea* | PZ336915 | PZ319093 | | | | PZ319061 | | | PZ324943 | | |
| Bc-1272 | *Vitus vinefera* | *B. cinerea* | PZ336916 | PZ319094 | | | | PZ319062 | | | | | |
| Bc-1273 | *Vitus vinefera* | *B. cinerea* | PZ336917 | PZ319095 | | | | | | PZ306465 | | | |
| Bc-1274 | *Vitus vinefera* | *B. cinerea* | PZ336918 | | | | | | | | | | |
| Bc-1281 | *Vaccinium sect cyanococcus* | *B. cinerea* | | PZ319096 | PZ858917 | PZ858941 | | | | | | | |
| Bc-1285 | *Vaccinium sect cyanococcus* | *B. cinerea* | PZ336919 | PZ319097 | | | PZ336845 | | PZ324890 | | | | |
| Bc-1286 | *Vaccinium sect cyanococcus* | *B. cinerea* | | PZ319098 | PZ858918 | PZ858942 | | | | | | | |
| Bc-1288 | *Vaccinium sect cyanococcus* | *B. cinerea* | | PZ319099 | PZ858919 | PZ858943 | | | PZ324891 | | | | |
| Bc-1291 | *Vaccinium sect cyanococcus* | *B. cinerea* | | PZ319100 | PZ858920 | PZ858944 | PZ336846 | PZ319063 | PZ324892 | | | | |
| Bc-1293 | *Vaccinium sect cyanococcus* | *B. cinerea* | PZ336920 | PZ319101 | PZ858921 | PZ858945 | PZ336847 | | PZ324893 | | PZ324944 | | |
| Bc-1297 | *Vaccinium sect cyanococcus* | *B. cinerea* | | PZ319102 | PZ858922 | PZ858946 | | | | | | | |
| Bc-1298 | *Rubus fruticosus* | *B. cinerea* | | PZ319103 | | | | | | | | | |
| Bc-1299 | *Rubus fruticosus* | *B. cinerea* | | | | | | PZ319064 | | | | | |
| Bc-1304 | *Rubus idaeus* | *B. cinerea* | | PZ319104 | PZ858923 | PZ858947 | | | | | | | |
| Bc-1309 | *Rubus idaeus* | *B. cinerea* | | PZ319105 | | | PZ336848 | | PZ324894 | | | | |
| Bc-1311 | *Rubus idaeus* | *B. cinerea* | PZ336921 | PZ319106 | PZ858924 | PZ858948 | PZ336849 | | PZ324895 | | | | PZ324957 |
| Bc-1313 | *Fragaria x ananassa* | *B. cinerea* | | | | | PZ336850 | PZ319065 | | | | | |
| Bc-1327 | *Fragaria x ananassa* | *B. cinerea* | | PZ319107 | PZ858925 | PZ858949 | PZ336851 | PZ319066 | PZ324896 | | | | |

| | | | | | | | | | | | | | |
|---|---|---|---|---|---|---|---|---|---|---|---|---|---|
| Bc-1328 | *Fragaria x ananassa* | *B. cinerea* | | | | | | | | | | PZ319047 | |
| Bc-1332 | *Fragaria x ananassa* | *B. cinerea* | | PZ319108 | PZ858926 | PZ858950 | | | | | | | |
| Bc-1334 | *Fragaria x ananassa* | *B. cinerea* | | PZ319109 | PZ858927 | PZ858951 | PZ336852 | | PZ324897 | | PZ324945 | | |
| Bc-1340 | *Fragaria x ananassa* | *B. cinerea* | | PZ319110 | PZ858928 | PZ858952 | PZ336853 | | PZ324898 | | | | |
| Bc-1345 | *Fragaria x ananassa* | *B. cinerea* | | PZ319111 | | | PZ336854 | | | | PZ324946 | | |
| Bc-1348 | *Fragaria x ananassa* | *B. cinerea* | | PZ319112 | PZ858929 | PZ858953 | PZ336855 | | PZ324899 | | | | |
| Bc-1351 | *Fragaria x ananassa* | *B. cinerea* | | | | | | | PZ324900 | | | | |
| Bc-1372 | *Fragaria x ananassa* | *B. cinerea* | | PZ319113 | | | PZ336856 | | | | | | |
| Bc-1376 | *Fragaria x ananassa* | *B. cinerea* | | PZ319114 | | | PZ336857 | | PZ324901 | | PZ324947 | | |
| Bc-1393 | *Fragaria x ananassa* | *B. cinerea* | | | | | PZ336858 | PZ319067 | PZ324902 | | | | |
| Bc-1397 | *Fragaria x ananassa* | *B. cinerea* | | | | | PZ336859 | | PZ324903 | | | | |
| Bc-1398 | *Fragaria x ananassa* | *B. cinerea* | | | | | PZ336860 | | | | | | |
| Bc-1401 | *Fragaria x ananassa* | *B. cinerea* | | PZ319115 | PZ858930 | PZ858954 | PZ336861 | | PZ324904 | | PZ324948 | | |
| Bc-1402 | *Fragaria x ananassa* | *B. cinerea* | PZ336922 | PZ319116 | PZ858931 | PZ858955 | PZ336862 | | PZ324905 | | | | PZ324958 |
| Bc-1409 | *Fragaria x ananassa* | *B. cinerea* | | PZ319117 | PZ858932 | PZ858956 | | | | | | | |
| Bc-1411 | *Fragaria x ananassa* | *B. cinerea* | PZ336923 | | | | | | | | | | |
| Bc-1419 | *Fragaria x ananassa* | *B. cinerea* | | | | | PZ336863 | | PZ324906 | | PZ324949 | | |
| Bc-1423 | *Fragaria x ananassa* | *B. cinerea* | | PZ319118 | PZ858933 | PZ858957 | | | PZ324907 | | | | |
| Bc-1427 | *Fragaria x ananassa* | *B. cinerea* | | PZ319119 | PZ858934 | PZ858958 | | | PZ324908 | | | | |
| Bc-1434 | *Fragaria x ananassa* | *B. cinerea* | | | | | | | | | | PZ319048 | |
| Bc-1435 | *Fragaria x ananassa* | *B. cinerea* | | | | | | | | | | PZ319049 | |

| | | | | | | | | | | | | | |
|---|---|---|---|---|---|---|---|---|---|---|---|---|---|
| Bc-1446 | *Fragaria x ananassa* | *B. cinerea* | PZ336924 | | | | | | | | PZ324950 | | |
| Bc-1450 | *Fragaria x ananassa* | *B. cinerea* | | | | | | | | | | PZ319050 | |
| Bc-1467 | *Fragaria x ananassa* | *B. cinerea* | PZ336925 | PZ319120 | PZ858935 | PZ858959 | PZ336864 | PZ319068 | PZ324909 | | | | PZ324959 |
| Bc-1468 | *Fragaria x ananassa* | *B. cinerea* | | PZ319121 | PZ858936 | PZ858960 | | | | | | | |
| Bc-1469 | *Fragaria x ananassa* | *B. cinerea* | | | | | | | | | | PZ319051 | |
| Bc-1470 | *Fragaria x ananassa* | *B. cinerea* | | PZ319122 | PZ858937 | PZ858961 | | | PZ324910 | | | | |
| Bc-1471 | *Fragaria x ananassa* | *B. cinerea* | | | | | PZ336865 | | | | | | |
| Bc-1477 | *Fragaria x ananassa* | *B. cinerea* | | PZ319123 | | | PZ336866 | | PZ324911 | | | | |
| Bc-1486 | *Fragaria x ananassa* | *B. cinerea* | | PZ319124 | | | PZ336867 | | PZ324912 | | | | |
| Bc-1488 | *Vitus vinifera* | *B. cinerea* | PZ336926 | | | | | PZ319069 | | | | | PZ324960 |
| Bc-1489 | *Vitus vinifera* | *B. cinerea* | | | | | | | PZ324913 | | | | |
| Bc-1492 | *Vitus vinifera* | *B. cinerea* | | PZ319125 | PZ858938 | PZ858962 | | | PZ324914 | | | | |
| Bc-1498 | *Vitus vinifera* | *B. cinerea* | | | | | PZ336868 | | | | | | |
| Bc-1508 | *Vitus vinifera* | *B. cinerea* | | PZ319126 | PZ858939 | PZ858963 | | | PZ324915 | | | | |
| Bc-1516 | *Vitus vinifera* | *B. cinerea* | | PZ319127 | | | PZ336869 | | PZ324916 | | | | |
| Bc-1528 | *Vitus vinifera* | *B. cinerea* | PZ336927 | | | | PZ336870 | PZ319070 | | | PZ324951 | | |
| Bc-2189 | *Fragaria x ananassa* | *B. cinerea* | | | | | | | | | | PZ319052 | |
| Bc-2193 | *Fragaria x ananassa* | *B. cinerea* | PZ336928 | PZ319128 | | | PZ336871 | PZ319071 | PZ324917 | | PZ324952 | PZ319053 | PZ324961 |
| Bc-2194 | *Fragaria x ananassa* | *B. cinerea* | | | | | | | | | | | PZ324962 |
| Bc-2195 | *Fragaria x ananassa* | *B. cinerea* | PZ336929 | PZ319129 | | | PZ336872 | | PZ324918 | | PZ324953 | | |
| Bc-2202 | *Fragaria x ananassa* | *B. cinerea* | | | | | PZ336873 | | PZ324919 | | PZ324954 | | |

| | | | | | | | | | | | | | | | |
|---|---|---|---|---|---|---|---|---|---|---|---|---|---|---|---|
| Bc-2205 | *Fragaria x ananassa* | *B. cinerea* | PZ336930 | PZ319130 | | | | | | | | | PZ324963 | | |
| Bc-2207 | *Fragaria x ananassa* | *B. cinerea* | PZ336931 | | | | | | PZ324920 | | PZ324955 | | | | |
| Bc-2210 | *Fragaria x ananassa* | *B. cinerea* | | | | | PZ336874 | | | | | | | | |
| Bc-2215 | *Vaccinium sect cyanococcus* | *B. cinerea* | | | | | | | | | | PZ319054 | | | |
| Bc-2225 | *Vaccinium sect cyanococcus* | *B. cinerea* | PZ336932 | | | | PZ336875 | | PZ324921 | | PZ324956 | | | | |
| Bc-2230 | *Fragaria x ananassa* | *B. cinerea* | | PZ319131 | | | | | PZ324922 | | | | | | |
| Bc-2232 | *Fragaria x ananassa* | *B. fragariae* | | | | | | | | | | | | PZ319039 | PZ319042 |
| Bc-2233 | *Fragaria x ananassa* | *B. cinerea* | PZ336933 | | | | | | | | | PZ319056 | | | |
| Bc-2235 | *Fragaria x ananassa* | *B. cinerea* | PZ336934 | | | | | | | | | PZ319057 | | | |
| Bc-2240 | *Fragaria x ananassa* | *B. cinerea* | PZ336935 | | | | | | | | | PZ319055 | | | |
| Bc-2249 | *Fragaria x ananassa* | *B. fragariae* | | | | | | | | | | | | PZ319040 | PZ319043 |
| Bc-2252 | *Fragaria x ananassa* | *B. fragariae* | | | | | | | | | | | | PZ319041 | PZ319044 |

**Table S4.** Changes found in the *Mrr1* gene for a selection of fludioxonil resistant isolates ($n = 9$). All changes relative to reference strain B05.10. +/- indicates presence/absence. Capital letters indicate specific residue change. Grey boxes indicate published changes associated with overexpression of *AtrB* (MRD1).

| Change | Bc-1246 | Bc-1270 | Bc-1271 | Bc-1272 | Bc-1291 | Bc-1327 | Bc-1393 | Bc-1467 | Bc-1528 |
|---|---|---|---|---|---|---|---|---|---|
| ::6bp[a] | - | - | - | - | - | 88 | 67, 88 | - | 67, 88 |
| Δ6bp[a] | - | - | - | - | 67-72 | - | - | - | - |
| A22P | - | + | + | + | - | - | + | + | + |
| A23P | - | + | + | + | - | - | - | + | - |
| S30P | - | + | + | + | - | - | - | + | - |
| A33T[b] | - | + | + | + | - | - | - | + | - |
| S82N | - | - | - | - | - | + | - | - | - |
| Y119D | - | + | + | + | - | + | + | + | + |
| ::18bp | - | + | + | + | - | + | + | + | + |
| N164T | - | + | + | + | - | + | + | + | + |
| I228T | - | + | + | + | - | - | + | + | + |
| P258S | - | + | + | + | - | + | + | + | + |
| V287A/S | - | A | A | A | - | A | S | A | S |
| A289S | - | S | S | S | - | S | S | S | S |
| A296T[cd] | - | - | - | - | - | - | + | - | - |
| N312Q | - | + | + | + | - | + | + | + | + |
| T352A | - | + | + | + | - | + | + | + | + |
| D354Yb[c] | - | + | + | + | - | - | - | + | - |
| I359T | - | - | - | - | - | + | - | - | - |
| A361T | - | - | - | - | - | + | - | - | - |
| ::21bp | - | + | + | + | - | - | + | + | + |
| Q381K | - | + | + | + | - | + | + | + | + |
| Q382E | - | + | + | + | - | + | + | + | + |
| V392I | - | + | + | + | - | + | + | + | + |
| M431I | - | + | + | + | - | + | + | + | + |
| M432S/T[c] | - | S | S | S | - | S | T | S | T |
| S437T | - | + | + | + | - | + | + | + | + |
| I443L[c] | - | + | + | + | - | + | + | + | + |
| I445F | - | + | + | + | - | + | + | + | + |
| T469M | - | - | - | - | - | + | - | - | - |
| I492V | - | + | + | + | - | - | + | + | + |
| L497V | - | + | + | + | - | - | + | + | + |
| A498T | - | + | + | + | - | - | + | + | + |
| G499C | - | + | + | + | - | - | + | + | + |
| Y510F | - | + | + | + | - | - | + | + | + |
| C511S | - | + | + | + | - | - | + | + | + |
| I513V | - | + | + | + | - | - | + | + | + |
| V524A | - | + | + | + | - | - | + | + | + |
| I558L | - | - | - | - | - | + | - | - | - |
| F568S[c] | - | - | - | - | - | - | + | - | + |

| | | | | | | | | | |
|---|---|---|---|---|---|---|---|---|---|
| F570H | - | - | - | - | - | + | - | - | - |
| V579A | - | + | + | + | - | - | + | + | + |
| E601G | - | + | + | + | - | + | + | + | + |
| G602S | - | + | + | + | - | + | + | + | + |
| A615V[d] | - | - | - | - | - | - | - | - | + |
| G620A | + | - | - | - | - | - | - | - | + |
| R627K | - | + | + | + | - | + | + | + | + |
| R634K | - | - | - | - | - | - | + | - | + |
| R656L | - | + | + | + | - | + | + | + | + |
| N666D/G[c] | - | D | D | D | - | D | G | D | G |
| A668G | - | + | + | + | - | + | + | + | + |
| G670E | - | + | + | + | - | + | + | + | + |
| C671F | - | + | + | + | - | + | + | + | + |
| C682R | - | + | + | + | - | + | + | + | + |
| S684P | - | + | + | + | - | + | + | + | + |
| G702Nb[c]/S | - | N | N | N | - | S | S | N | S |
| G710C | - | + | + | + | - | + | + | + | + |
| C744G | - | + | + | + | - | + | + | + | + |

[a]: indicates nucleotide/s deleted or site of insertion

[b]: Li et al., 2014

[c]: Fernandez-Ortuno et al., 2015

[d]: Leroch et al., 2013
